# Paired single nucleus multiome analysis identifies disrupted *cis*-regulatory networks in the *substantia nigra* of donors with Parkinson’s Disease and Lewy Body Dementia

**DOI:** 10.64898/2026.12.08.772279

**Authors:** Adam Catching, Rachel Y. Jiang, Cory A. Weller, Sarah Bromberek, Fangle Hu, Pavan K. Auluck, Bailey Rawlinson, Michael DeTure, Kate Andersh, Andrew F. Teich, Erica Engelberg-Cook, Dennis W. Dickson, Stefano Marenco, Mike A. Nalls, Andrew B. Singleton, Mark R. Cookson, Xylena Reed

## Abstract

Parkinson’s disease (PD) and Lewy Body Dementia (LBD) are both progressive neurodegenerative diseases characterized by the presence of Lewy bodies in the brain. PD is primarily a movement disorder in which the *substantia nigra* (SN) shows significant degeneration of dopaminergic neurons, while LBD is a form of dementia that can include parkinsonian features, but primarily affects the cerebral and limbic cortices. Despite both diseases having accumulation of a-synuclein, the SN has not been extensively studied at the single cell level in LBD, and PD studies have been relatively small due to the scarcity of tissue. In this study we generated paired single-nuclei gene expression plus chromatin accessibility in the *substantia nigra*, across 34 PD, 73 LBD, and 71 neurotypical controls to examine the cellular and molecular signatures associated with each disease. We characterized the gene expression and chromatin accessibility of 588,000 high quality nuclei spanning 12 broad cell types, and identified enriched transcription factor binding motifs by cell type and disease state. These data were used to interrogate known disease associated genes, *SNCA* and *LRRK2*, where we show *in vivo* support for cell-type restricted *cis*-regulatory networks across 177 donors. Analysis of differentially expressed genes by diagnosis identified dysregulation of thousands of genes across PD and LBD, including some overlapping genetic risk loci. Motif-gene correlations in astrocytes showed disease associated shifts in gene regulatory networks and nominated members of the AP-1 transcription factor complex as drivers of expression changes. This study explores the power of single nuclei multiome data to dissect the molecular pathology of neurodegeneration and providing genomic context for predicted risk genes, allowing for better integration with GWAS results and understanding of these complex diseases.

## Introduction

Parkinson’s disease (PD), Dementia with Lewy Bodies (DLB) and Parkinson’s Disease with Dementia (PDD) are neurodegenerative diseases that are pathologically defined by the intraneuronal aggregation of alpha-synuclein in Lewy bodies found on post-mortem examination ^1,2^. PDD and DLB are placed under the overarching term of Lewy Body Dementia (LBD) and are clinically defined by the timing of a dementia diagnosis, where DLB patients exhibit dementia-like symptoms before or within one year of a PD diagnosis, and PDD patients are diagnosed if they show dementia symptoms more than one year after the presentation of motor symptoms ^3^. Pathologically, PDD and DLB are indistinguishable. While the cellular basis of motor symptoms in PD is well established as a selective degeneration of dopaminergic neurons in the *substantia nigra* (SN), the molecular processes that lead to dementia in LBD are not well characterized. Additionally, due to LBD having more significant effects in the cerebral and limbic cortices, the SN has not been well studied in these individuals.

Single nuclei RNA sequencing (snRNAseq) has been used to define cell types and characterize specific disease related transcriptional states in the human brain, particularly in the pre-frontal cortex ^4–6^. Unlike the prefrontal cortex, the SN is a very small region located deep within the midbrain, making it difficult to access and obtain for large scale post-mortem studies. Recent works have begun characterizing the transcriptome of the human SN at a single cell level, starting in 2020 with 5000 cells from neurotypical individuals ^7^. Increasing the number of cells led to more refined cell type and subtype clusters ^8^, such *RIT2* expressing neurons that are proposed to be selectively lost in PD ^9^. As study size has increased to include more individuals with PD, our understanding of molecular and cellular mechanisms that are dysregulated in disease has expanded ^10^. However, a critique of many available datasets is that they are focused on European ancestry individuals and, as such, any results may not be generalizable to other ancestry groups ^11^. Additionally, the SN has not been a major focus of study in LBD, despite the presence of parkinsonian symptoms in a subset of patients. Considering the inclusion of Lewy bodies in both diseases, we hypothesized that there would be overlapping features at the molecular and cellular level as well.

To address these critiques, we used a combined assay for snRNAseq and single-nucleus Assay by Transposase-Accessibility Chromatin sequencing (snATACseq) (multiome) ^12^ to profile the transcriptome and chromatin accessibility within the same cells of individuals with PD, LBD or neurologically unaffected donors. We generated a single nucleus multiome gene expression and chromatin accessibility atlas of the SN across a set of 177 ancestrally diverse, post-mortem donors with high quality data in more than 500,000 distinct cells. Pseudobulked chromatin accessibility within each cell type was used to identify putative *cis*-regulatory elements, enrichment for accessibility of transcription factor binding sites (TFBS), and transcriptional regulation networks for each cell type ^13^. Comparison of peaks across cell types showed that while many peaks are shared across cell types, there are also large sets of cell type specific peaks, with neurons having the greatest numbers of unique peaks, reflecting their dynamic transcriptional activity.

We used this data to validate the presence of cell type restricted cis-regulatory elements at two PD genes, *SNCA* and *LRRK2,* showing correlations between chromatin accessibility, transcription factor expression, and TFBS motif enrichment. Analysis of differentially expressed genes within each cell type revealed a small number of genes significantly changed between PD and LBD, as well as hundreds of disease specific changes, and many dis-regulated genes shared between the two diagnoses. Incorporation of disease-associated genes nominated microglia and astrocytes for further analysis, where we identified increases in the proportion of reactive subtypes in donors with disease. Cell-cell communication analysis revealed increased expression of ligands in PD astrocytes that are predicted to interact with receptors in neurons that may be responsible for re-wiring synapses during neurodegeneration. Correlation of chromatin accessibility and gene expression profiles then nominated *MAFK* as a transcriptional regulator of *TENM4* expression in reactive astrocytes, with increased expression of *TENM4* in PD and LBD. These insights further identify regulatory pathways in both previously associated and novel genes, paving the way to investigate pathways for treatment of these diseases.

## Results

### Generation of a single-nucleus multiome atlas in the *substantia nigra*

In this study, we collected 177 post-mortem SN tissue samples from neurologically unaffected controls (n=71), and donors pathologically diagnosed with PD (n=34) or LBD (n=72) across genetic ancestries for single nucleus multiome analysis for transcriptomics and chromatin accessibility in the same cells (Fig. S1A). The majority of donors were of European (n=74, 41.6%) and Black or African-American (n=61, 34.3%) ancestries, and there were an additional 21 individuals reported as Latino or Hispanic ethnicity (Table S1). To enrich genetic heterogeneity there were also small numbers of donors of Asian or Asian-American (n=13), Eastern Indian (n=2), Native American (n=1), and mixed race (n=1) ancestries. Functional variants with similar consequences are predicted to be shared across ancestry groups, although tagging variants may differ across genetic ancestries, therefore combining these samples into one analysis increases our power for discovery across more donors. Given that PD is reported to be about 1.5 times more prevalent in men than women ^14^ it is unsurprising that donors were made up of almost two times as many males as females (114 male, 67 female, Fig. S1B). Male donors had a slightly lower average age at death (72.3 years ±10.2, Fig. S1C) than females (74.8 years ±11.6). Neurologically unaffected donors aged at least 50 years at death were selected as controls with an average age of 67.7 years ( SD = ±11.3, Fig. S1D). Donors with a neuropathological diagnosis of PD or LBD ranged in age from 50 to over 90 years old with an average age of 74.6 years (SD = ±8.6) for PD and 78.2 years (SD = ±8.5) for LBD). These age distributions were significantly shifted older from the controls (p=7.4×10^-4^ for PD and p=9.7×10^-8^ for LBD), and therefore age was used as covariate in all post-processing analyses.

Sample preparation, sequencing and pre-processing was completed as previously described (see methods) ^15^. Filtering at the per-sample level removed nuclei with high ambient RNA, high percentage of mitochondrial and ribosomal RNA, and low gene counts. Chromatin accessibility was filtered in parallel to remove nuclei with low fragment counts and low transcription start site enrichment scores. After preprocessing, all samples were merged into modality-specific objects, one containing the gene expression matrix, and one with the chromatin accessibility data. Multi-dimensional scaling and embedding was then completed on each modality, followed by merging to generate an integrated UMAP with both gene expression and chromatin accessibility for each nucleus.

A first round of cell typing was completed using overrepresentation analysis of previously reported cell type gene markers ^8,9,16,17^ on the gene expression object and labels were transferred to the chromatin accessibility object using nuclei barcodes. Then, nuclei with a low number of genes for a given cell type or clusters with a high median doublet score (> 0.05) were removed, followed by a second round of UMAP calculation (Fig. S1E). The minimum number of genes expressed per cell type was determined by fitting a gaussian kernel density estimate to the total number of expressed genes per nuclei, then taking the smallest value local minimum (see methods). This resulted in a final merged object of 588,770 high-quality nuclei, with an average of 4,107 (+/-1,530, SD) nuclei per donor. All nuclei retained in the final filtered gene expression and chromatin accessibility atlases exhibited low percentage of mitochondrial genes (median 0.03%, 95% CI [0.0%, 3.16%]), Fig. S1F,G), low doublet score (median 0.02, 95% CI [0.01, 0.11]), (Fig. S1H,I), high number of genes expressed (median genes 1,733, 95% CI [1,217, 5,261]), Fig, S1J,K) and high number of chromatin fragments (median fragments per cell 3,802, 95% CI [1,963, 15,192]), (Fig, S1L,M). Sample metadata was projected onto the weighted nearest neighbors (WNN) UMAP, with homogeneous mixing of diagnosis (Fig. S1N) and sex (Fig. S1O) within clusters, except for one neuronal cluster. Across the eight batches (Fig. S1P) and eleven brain bank sources (Fig. S1Q), only this one cluster appeared to have minor batch effects, and therefore sex, batch, and brain bank were used as covariates in all post-processing analyses.

In the final dataset we identified twelve broad cell types, which were made up of neuronal cell types (dopaminergic neurons (dopa. neurons), excitatory neurons (excit. neurons), and inhibitory neurons (inhib. neurons), four glial cells (astrocytes, microglia, oligodendrocyte precursor cells (olig. precur. cells), and oligodendrocytes), four other support cell types (endothelial cells, ependymal cells, fibroblasts, pericytes), and peripheral immune T cells (Fig. 1A). Cell type marker genes showed expected expression patterns across all cell types. (Fig. 1B). Characterization of the top expressed genes by cell type returned genes not used in the annotation step, but many were expected, including G protein-activated inward rectifier potassium channel 2 (*KCNJ6*) for dopaminergic neurons and laminin subunit alpha-2 (*LAMA2*) for fibroblasts, Fig. S2A). There was heterogeneity in cell type composition across samples, but glial cell types consistently had the highest representation across all samples with oligodendrocytes (320,152), microglia (98,063), and astrocytes (57,321) having the largest number of cells across all donors (Fig. S2B). Neuronal types made up about 5% of the total with 18,379 inhibitory neurons, 7,662 excitatory neurons, and 5,078 dopaminergic neurons.

**Figure 1:**
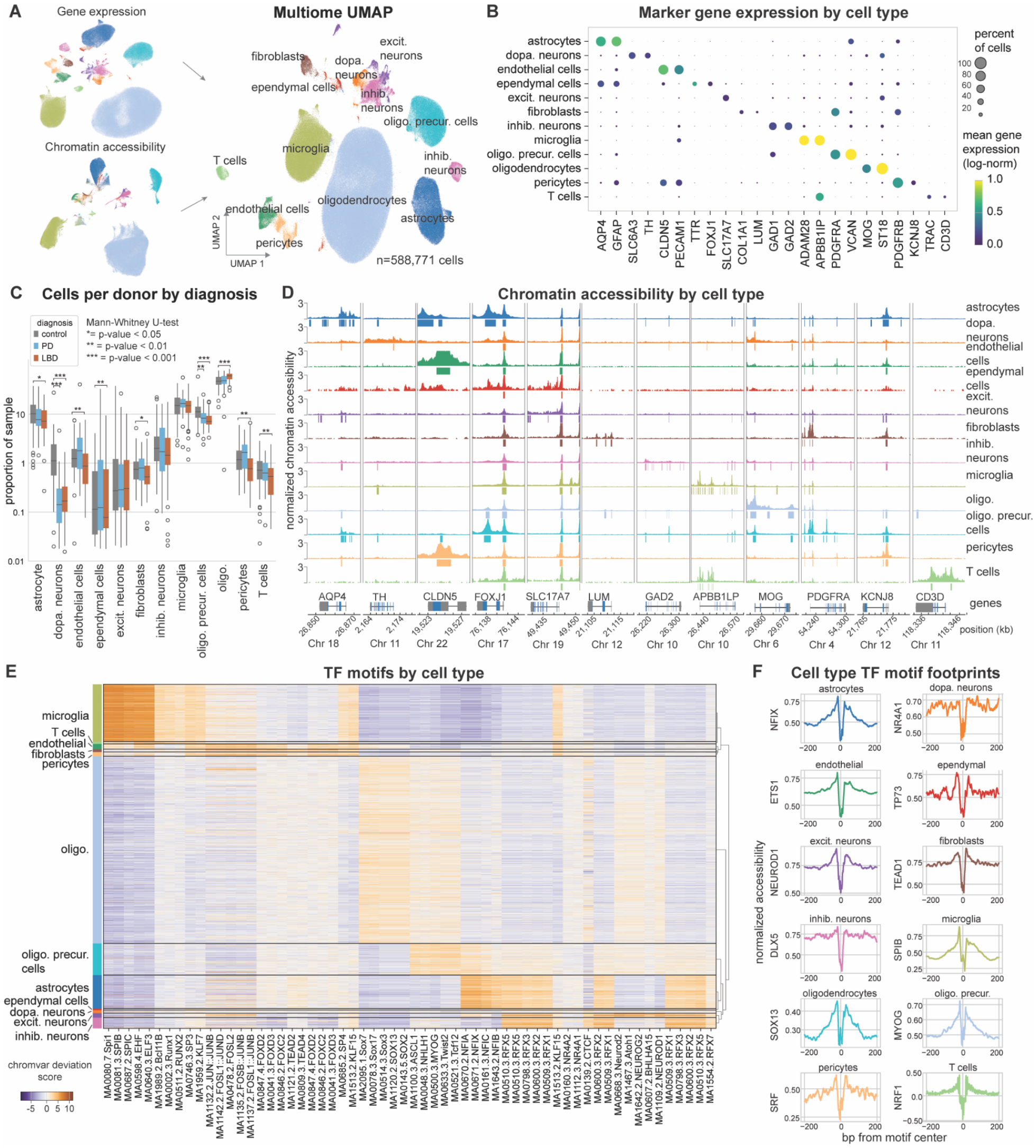
Characterization of gene expression and chromatin accessibility in the substantia nigra. A) UMAPs of gene expression, chromatin accessibility, and integrated multiome colored by cell type. B) Log-normalized transcript counts of marker genes used to define each cell type. C) Cell type fraction for each sample, grouped by diagnosis on log scale. D) Chromatin accessibility by cell type at representative cell type marker loci. E) Top five enriched chromvar TF motifs in each cell type. F) TF footprinting for specific TFs predicted to be active in each cell type, determined by the average chromatin accessibility centered around the TF motif.

To test if the donor diagnosis affected the recovered proportions of each cell type, we plotted cell type proportions for each sample by diagnosis (Fig. 1C). Mann-Whitney U-test revealed multiple significant changes in proportions for PD and LBD relative to unaffected control donors. Dopaminergic neurons made up only 1.11% of all control nuclei and, as expected, were further depleted in PD (0.13%, p = 5.6×10^-3^) and LBD (0.15%, p = 2.4×10^-5^), consistent with established dopaminergic neuron degeneration during PD progression. Oligodendrocyte precursor cells were also significantly depleted in PD dropping from 11.3% in unaffected controls to 8.3% in PD (p = 0.048) and 7.1% in LBD (p = 2.7×10^-6^). A potentially compensatory increase in oligodendrocyte proportions from 47.1% to 61.0% was specific to LBD cases (p = 5.3×10^-9^). Finally, reduced nuclei recovery for astrocytes (10.2% to 7.2%, p = 0.019), endothelial cells (1.2% to 0.8%, p = 0.023), pericytes (1.1% to 0.75%, p = 0.04), and T cells (0.71% to 0.53%, p = 0.01) were all seen in LBD but not PD.

Analysis of chromatin accessibility around the loci encoding cell-type marker genes showed a general increase in accessibility across the gene body for their associated cell type, while promoter accessibility was often high across all cell types (Fig. 1D). Chromatin accessibility was also used to identify cell type-enriched transcription factor (TF) motifs by ranking accessible TFBSs in each cell type (Fig. 1E). TF footprinting analysis showed *in silico* validation that a subset of predicted TFBS were actively bound by TFs relevant for the development or function of each cell type (Fig. 1F) ^18–28^.

### Characterization of chromatin accessibility across cell types

Since chromatin accessibility in the SN has not previously been well characterized, we first used this dataset to examine patterns of accessibility across and within cell types using all donors, regardless of diagnosis. Peaks were called in each cell type separately, then a consensus peak set was compiled to identify genomic regions that were either shared or unique across specific cell types using previously described methods ^29,30^. Approximately 19,000 peaks were shared across all cell types, with the next largest shared set being between excitatory and inhibitory neurons (Fig 2A). Each cell type had a unique set of peaks ranging from 3,547 in Ependymal Cells to about 60,000 cell type specific peaks each in both excitatory and inhibitory neurons. Further characterization of the 19,000 peaks shared across all cell types showed that the majority of peaks were located in promoter regions, defined as overlapping or being within 200 bp of a transcription start site (TSS) ^31,32^. This pattern was found across all chromosomes, except for chromosome 21, which has the lowest number of genes of any autosome (Fig. 2B). There were fewer cell type specific peaks overlapping promoters than in the shared peak set, with 1-5% found to be promoters (Fig. 2C). Cell type specific peak sets were then used as input for the Genomic Regions Enrichment of Annotations Tool (GREAT) analysis ^33^ to identify genes associated with each peak and measure enrichment of pathways or functions. This analysis identified the predicted ontologies for most cell types (Fig. S3A-I). For example, despite there only being 5,859 cell type specific peaks called in the T cell cluster, analysis of the top twenty significant gene ontology terms showed enrichment for processes related to T cell function including regulation of immune system process, immune response, and lymphocyte activation (Fig. 2D).

**Figure 2:**
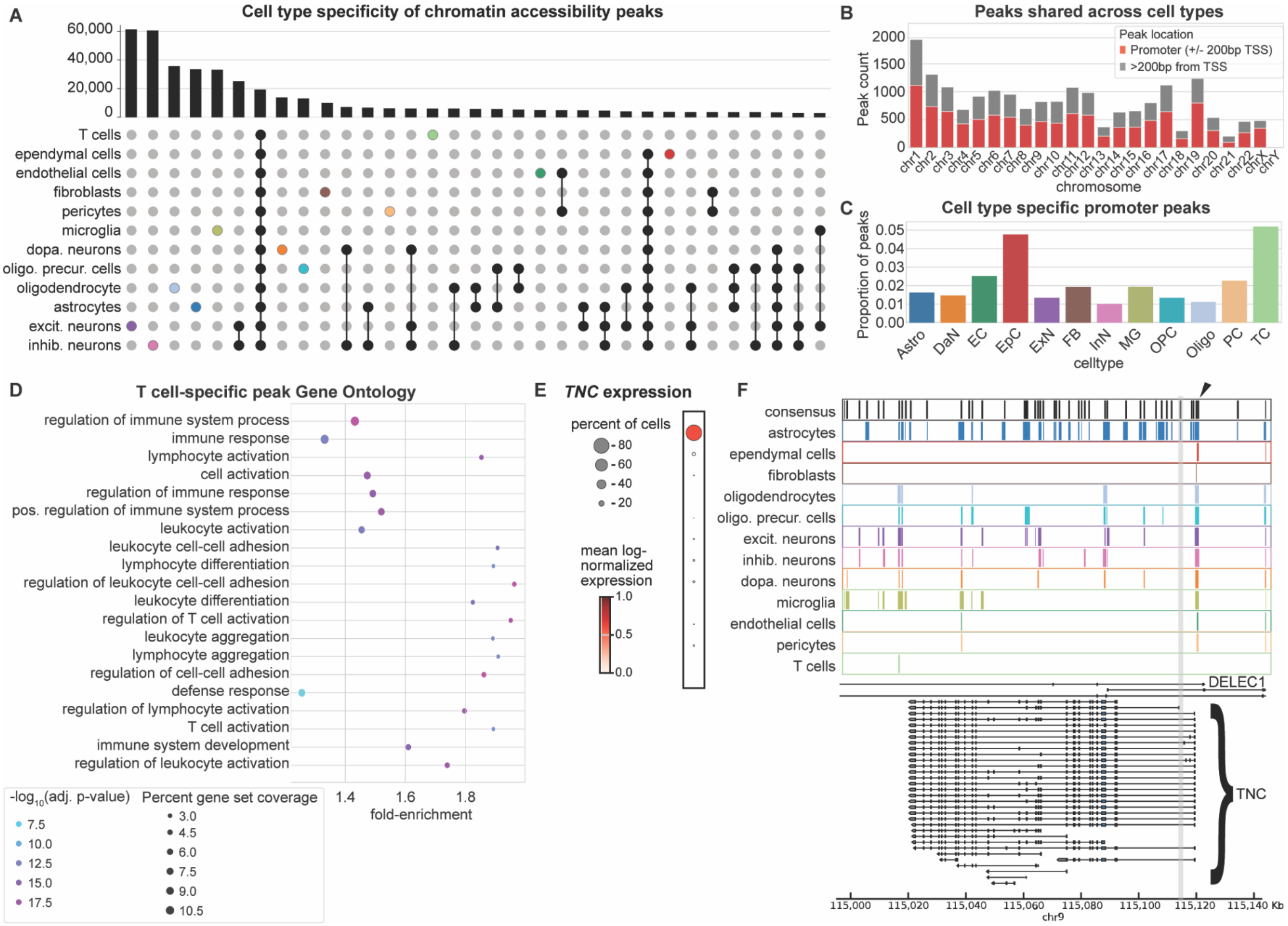
Attributes of chromatin accessibility peaks. A) Chromatin accessibility consensus peaks, grouped by which cell types contain contributing peaks (x-axis barplot) and the total number of peaks originating from each cell type (y-axis barplot). Peaks sets unique to one cell type are highlighted with the respective color, and the peak sets shared across more than one cell type are black. B) Number of peaks shared across all cell types, grouped by chromosome. The total number of shared peaks are indicated in gray, and the subset of peaks in promoters is red. C) Proportion of peaks overlapping promoters within each cell type-specific peak set. D) Significant gene ontology terms, computed using over-representation analysis on genes specific to T cells using GREAT. E) Log-normalized gene expression of *TNC* across cell types. F) Locus plot of *TNC* chromatin accessibility across cell types. The gray bar shows the expression correlated cell type specific peak in astrocytes and the arrowhead shows the ENCODE predicted promoter overlapping peaks across cell types.

To determine if cell type specific promoter peaks were associated with cell type specific gene expression, we calculated the correlation between gene expression and chromatin accessibility at associated promoter regions across all cell types (Spearman rho = 0.34, p = 1.8×10^-59^, Fig. S4A). Filtering of this set to contain genes that showed cell-type specific log-normalized expression greater than 0.1 revealed a gene set with highly correlated accessibility and gene expression (Fig. S4B). T cells and microglia had the greatest number of uniquely expressed genes (19 and 10, respectively), followed by astrocytes (four), likely due to their specialized functions. One of the genes with the highest cell-type specific expression was *TNC*, which encodes the extracellular matrix protein Tenascin C and has been shown to have upregulated protein levels in the blood of Alzheimer’s Disease patients ^34^. In the SN, *TNC* was specifically highly expressed in astrocytes (Fig. 2E). Additionally, analysis of chromatin accessibility by cell type showed an astrocyte-specific peak that was highly correlated with expression (Spearman rho=0.599832, p = 3.24×10^-08^) overlapping the TSS of the ENST00000423613.7 transcript. Meanwhile, the ENCODE predicted promoter ^31,35^ for *TNC* was accessible in all cell types, except T-cells, despite the lack of *TNC* expression outside of astrocytes (Fig. 2F). This indicates that while single nuclei gene expression data alone may not provide high enough depth or coverage to identify cell type specific transcripts, the addition of single nuclei chromatin accessibility may at least enable the identification of cell type restricted alternate transcription start sites.

### Validation of cell-type restricted *cis*-regulatory elements in human brain

Next, we examined the gene expression and chromatin accessibility of the PD- and LBD-linked gene alpha-synuclein (*SNCA*) ^36–38^. *SNCA* was moderately expressed in all neuronal and glial cell types, except astrocytes where it was very lowly expressed (Fig. 3A). Expression was also notably low in fibroblasts, endothelial cells, pericytes and T cells. While chromatin accessibility peaks were present at the *SNCA* promoter in all cell types, we observed an increased number of chromatin peaks in oligodendrocytes, oligodendrocyte precursor cells, and all neuronal subtypes across the rest of the gene body and 3’ intergenic region (Fig. 3B). We hypothesized that some distal peaks would identify regions that act as *cis*-regulatory elements. To understand if common genetic variants could affect their function, we overlaid PD and LBD genome-wide association study (GWAS) single nucleotide variants (SNVs) at this locus. Multiple peaks in the 3’ intergenic (or intron 5 of the ENST00000673902.2 alternate transcript) and intron 4 regions each contained regions where peaks overlapped with disease-associated SNVs, however none of the SNVs at the 5’ end overlapped peaks.

**Figure 3.**
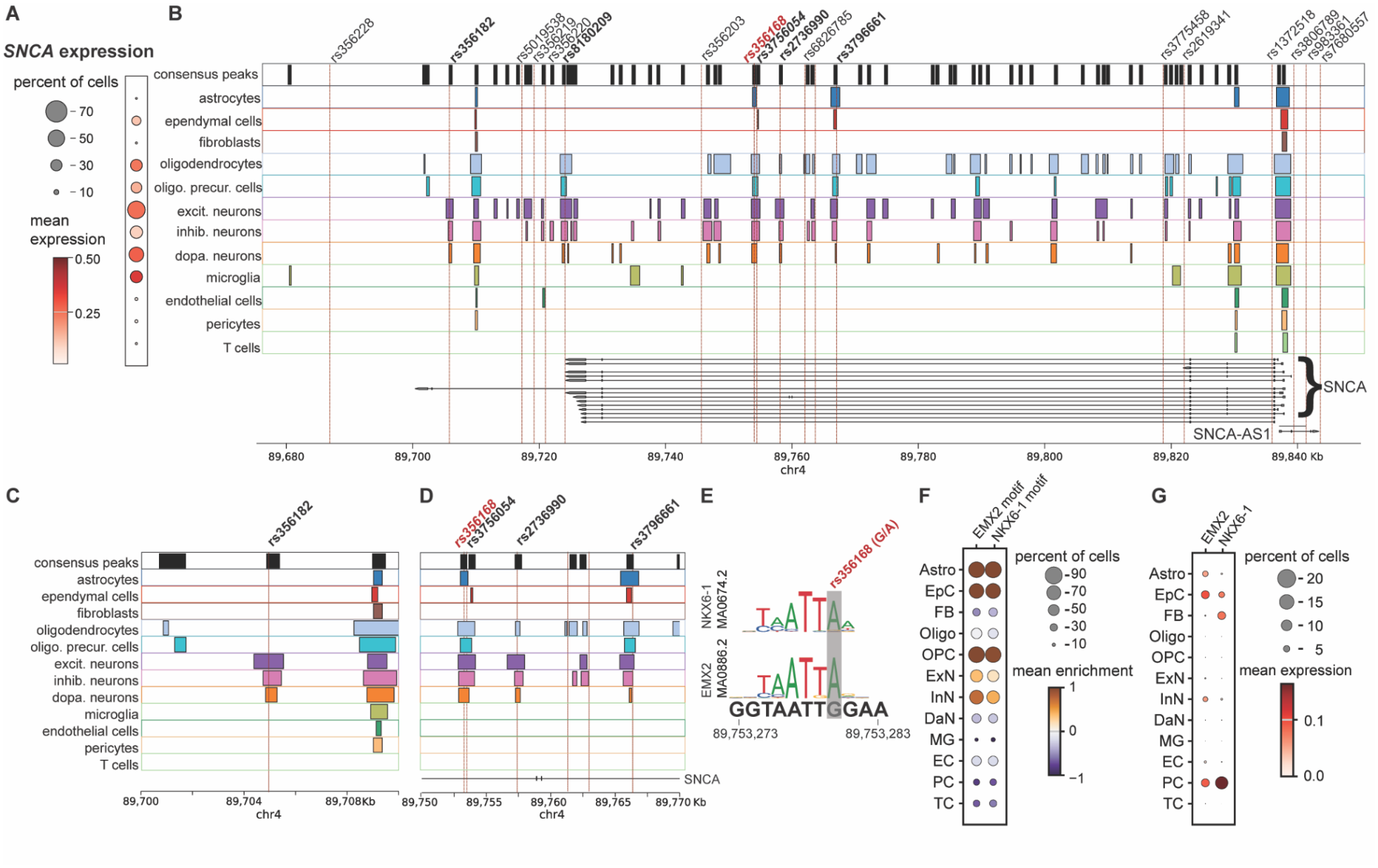
Characterization of chromatin accessibility at the *SNCA* locus across brain cell types. A) Log-normalized expression of *SNCA* across cell types. B) *SNCA* locus, with tracks showing chromatin accessibility in the consensus peaks (black) and peak sets for each cell type (colored by cell type). GWAS associated variants are overlaid in vertical lines, with variants that intersect chromatin peaks annotated with bold lettering. C) Zoom in of the 3’ end *SNCA* showing overlap of rs356182 with a neuron restricted peak D) Zoom in of an *SNCA* intron that contains multiple GWAS variants that overlap with chromatin peaks, including rs356168 (red). E) Sequence logo plots for NKX2-1 and EMX2 motifs that overlap rs356168, highlighted in gray. F) Motif accessibility enrichment plot based on chromVAR scores by cell type for EMX2 and NKX6-1. G) Mean expression of EMX2 and NKX6-1 in each cell type.

At the 3’ end, neuron-specific peaks overlapped with a PD-risk variant, rs356182 ^39^ (Fig 3C), and in intron 4, predicted PD-risk variants (rs2736990, and rs379661) were contained within two different peaks and two variants in linkage disequilibrium (LD) (rs356168, rs3756054) were found in a third peak (Fig. 3D). SNVs overlapping peaks were identified in all neuronal subtypes but were also present in astrocytes, oligodendrocyte precursor cells and oligodendrocytes. Although not a PD risk SNV, rs356168 is in LD with rs2736990 (r^2^= 1.0, G/A, MAF 0.4471) and is contained within a peak that intersects TF motifs for *EMX2* and *NKX6-1* (Fig. 3E). A previous study showed these TFs bind to the region in embryonic stem cell derived neurons, and identified preferential binding for the A allele, which results in lower *SNCA* expression, suggesting that this site behaves as a transcriptional repressor ^40^.

The region overlapping rs356168 was accessible in astrocytes, oligodendrocytes, oligodendrocyte precursor cells, excitatory neurons, inhibitory neurons and dopaminergic neurons. After motif enrichment analysis performed at the cell type level, we found genome-wide *EMX2* and *NKX6-1* motif accessibility was highest in astrocytes, ependymal cells, and oligodendrocyte precursor cells (Fig 3F). There were also moderate levels of enrichment for both TF motifs in excitatory and inhibitory neurons. However, gene expression of these TFs was only at appreciable levels in astrocytes, ependymal cells, fibroblasts and pericytes (Fig 3G). These same cell types exhibited moderate to low expression of *SNCA* in our analyses. While the excitatory and inhibitory neurons with high *SNCA* expression were accessible at this region, and had some enrichment for *EMX2* and *NKX6-1*, they did not show high expression of the corresponding transcription factors. Taken together, this data supports the hypothesis that these TFs do indeed play a role in downregulating *SNCA* expression by binding to this region in astrocytes. Our analysis also shows the utility of the data in breaking down the cell type specificity of *cis*-regulatory elements of the SN. Alongside the published *in vitro* data, our analysis suggests that the PD-associated variants in this region could be responsible for increasing *SNCA* levels in neurons of the SN and thereby increasing PD risk in carriers.

### Differentially expressed genes are increased in disease associated microglia from PD

We calculated differentially expressed genes (DEGs) between diagnoses for each cell type using dreampy ^41^. Overall, there were 3,027 total significant hits (logfc ≥|0.5|, adj. p<0.05) found in at least one cell type across both diseases, encompassing 2,146 unique genes (Fig. 4A, Table S2). No DEGs were detected in excitatory neurons, T cells, or ependymal cells for any comparison, likely due to their relatively lower cell numbers and thus reduced statistical power. More than three quarters of the DEGs found in PD were specific (1,465), but of the DEGs identified in LBD only a little over half were specific (596) with the rest (465) being shared with PD. The highest number of DEGs were identified in astrocytes (PD=903, LBD=351) and oligodendrocytes (PD=365, LBD=415) for both diagnoses (Fig. S5A). More than 200 genes were identified in PD inhibitory neurons (258) and microglia (216), while for LBD the cell type with the third highest number was microglia (116). There were 465 genes that were DEGs in both diagnoses, with most identified in the same cell type with the same direction of effect, however some genes were significant across multiple cell types.

**Figure 4:**
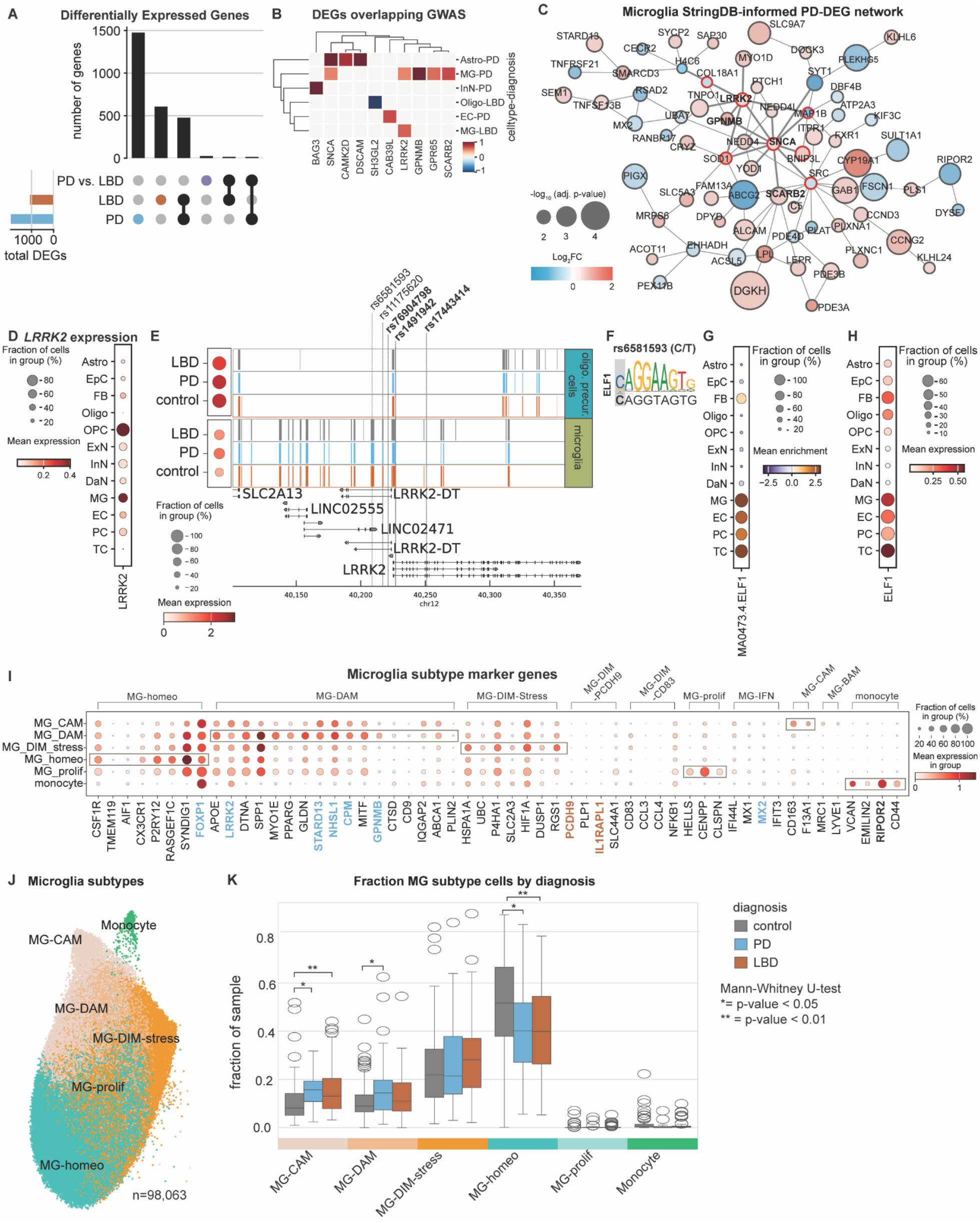
Differentially expressed genes are enriched for disease-associated genes in microglia. A) Upset plot showing the total number of differentially expressed genes for each disease and shared between disease. B) Log2 fold-change of reported PD-GWAS-associated genes that are differentially expressed, where hue intensity indicates negative (blue) or positive (red) fold change. C) Network of significant differentially expressed genes between control and PD in microglia. Network edges are informed from StringDB, node radii and hue indicated -log_10_(adj. p) and log_2_ fold-change, respectively. Genes outlined in red were part of the endocytosis gene ontology set. D) *LRRK2* expression across all cell types. E) Locus plot of *LRRK2* in oligo. precurs. cells and microglia, with chromatin accessibility peaks shown by diagnosis state. PD-GWAS variants are overlaid with vertical lines, variants that overlap peaks are bold. F) Zoomed in locus of rs6581593 with *ELF1* binding site. G) Enrichment of *ELF1* motifs in open chromatin across all cell types. H) Expression of *ELF1* pseudobulked by cell type. I) Expression of microglia subtype marker genes. Genes that were also identified as DEGs in microglia are bold and colored blue for PD, orange for LBD and black for both. Boxes highlight expression of marker genes in subtypes that were identified in our data. H) Microglia subtypes, illustrated on multiome WNN UMAP. I) Sample fraction of microglia, stratified by donor sample diagnosis. Changes in fractions tested for statistical significance by Mann-Whitney U-test.

To understand how these DEGs may be influenced by common genetic variants associated with PD and LBD we overlapped this list with PD-GWAS genes that were prioritized using a polygenic priority score ^42^ and all genes reported to be associated with LBD ^43^. Of these, ten were differentially expressed in at least one cell type (Fig. 4B). Most of these significant changes were found in astrocytes (3) and microglia (5) of PD donors, however *BAG3* levels were significantly increased in PD inhibitory neurons, *CAB39L* was increased in PD endothelial cells and *SH3GL2* expression was significantly decreased in oligodendrocytes of LBD. While we showed above that *SNCA* was expressed in many cell types, its expression was only significantly increased in PD astrocytes (logfc=1.55, adj. p =1.82E-03) and microglia (logfc=0.51, adj. p= 0.029). Pathway analysis of DEGs showed *SNCA*, *LRRK2,* and *SCARB2* all have reported interactions with proteins involved in regulation of synaptic vesicle recycling (gene ontology term 1903421) suggesting they may be disrupting different parts of the same pathway. To better understand how microglia DEGs interact, we generated a StringDB-inferred network for all microglia DEGs in PD. There were 216 total genes with significant changes in expression in PD microglia and the predicted protein-protein interactions showed *SNCA*, *LRRK2*, *GPNMB*, and *SCARB2* to be highly connected at the center of the inferred network (Fig. 4C). Genes with direct connections to *SNCA*, *LRRK2*, *GPNMB*, or *SCARB2* were enriched for members of the autophagy gene ontology set (GO:0006914). This is in line with previous work showing that microglia-based autophagy is critical for alpha-synuclein clearance ^44,45^.

*LRRK2*, which contains both common non-coding variants and familial coding variants associated with PD, was significantly upregulated in microglia from both PD (logfc=0.5, adj p=0.0209) and LBD (logfc=0.62, adj p=0.0163) (Fig. S5B). To understand how *LRRK2* expression is regulated, we examined the overall expression across all cell types and observed high levels in both microglia and oligo. precur. cells (Figure 4D). Characterization of the chromatin accessibility at the *LRRK2* locus across all cell types showed an increased number of peaks in these two cell types, but peaks were also present across neuronal types (Fig. S5C). We observed more chromatin accessibility in microglia localized to the 5’ upstream region of *LRRK2,* while OPCs had more peaks in intronic regions towards the 3’ end of the gene. Zooming in on the locus only in these cell types and splitting by diagnosis there did not appear to be a difference in peaks called in controls compared to PD or LBD samples (Fig. 4E). Additionally, expression of *LRRK2* was not significantly changed by diagnosis in oligodendrocyte precursor cells. This data suggests that the *cis-*regulatory elements used to regulate *LRRK2* expression in these two cell types are different, but the peaks within each cell type were not generally changed by disease status.

Two peaks upstream of *LRRK2* that were found in microglia but not oligo. precur. cells overlapped with PD-associated variants or variants in LD with GWAS variants. In addition, previous work done on rs6581593 shows overlap with a predicted *ELF1* binding site, and nominated the region as a *cis*-regulatory element for regulating *LRRK2* expression ^46^ (Fig. 4F). The increased sample size in the current study allowed us to investigate motif accessibility and TF expression for *ELF1* across all SN cell types. Motifs for *ELF1* were highly enriched genome-wide in microglia, endothelial cells, pericytes and T-cells (Fig. 4G), and expression of *ELF1* was high in the same cell types (Fig. 4H). Interestingly, there was moderate expression of *ELF1* in oligodendrocyte precursor cells, however accessibility enrichment for the motif in OPCs was very low. Microglia were the only cell type with high accessibility for the *ELF1* motif, high expression of *ELF1,* and high expression of *LRRK2* supporting a cell-type specific role for this *cis*-regulatory region. While there were also predicted motifs for *ZFP42* (Fig. S5D) and THRB (Fig. S5E) overlapping rs6581593 and rs11175620, respectively, there was no enrichment for either TF motif in microglia (Fig. S5F,G).

To further investigate the microglia profiles in PD and LBD, we mapped subtypes based on over representation analysis of gene expression of reported microglia subtypes ^5^. Seven PD-DEGs were also subtype marker genes, with all but two being in the disease associated microglia subtype (Fig. 4I). Within this dataset there were populations of microglia homeostatic (MG-homeo), disease associated microglia (MG-DAM), inflammation stress microglia (MG-DIM-stress), proliferating microglia (MG-prolif), capillary associated microglia (MG-CAM), and monocytes (Fig. 4J). The MG-homeo subtype had the highest proportion of cells in control samples, followed by MG-DIM-stress, MG-CAMs, and MG-DAMs (Fig. 4K). There were significant decreases in the proportion of MG-homeo cells in PD (p = 1.4×10^-2^, Mann Whitney U-test) and LBD (p = 2.9×10^-3^), and this change was accompanied by an increased proportion of MG-CAMs in both PD p = 2.1×10^-2^) and LBD conditions (p = 8.3×10^-3^), and MG-DAM were only increased in PD (p = 1.5×10^-2^). These results suggest the MG-DAM response is stronger in PD than LBD, likely reflecting the higher burden of pathology in the SN.

### Using motif-gene links to identify disease specific transcription factor networks

While it is straightforward to analyze differentially enriched motifs by celltype, we next wanted to characterize TF motif to gene links that were altered by disease state. First, motif-gene links were computed using Pearson correlation on pseudobulked, log-normalized gene expression and mean TF motif enrichment by cell type in the control samples (Fig. 5A). Then, significant correlations were filtered based on Pearson r^2^ > 0.5 and adjusted p < 0.05 and were then defined as a motif-gene link (Table S3). On average there were 12.1 genes linked per TF motif, with astrocytes having the highest average number of motifs correlated per gene (16.1) and T cells the lowest number (1, Fig. S6A). Glial cells (oligo. precur. cells, astrocytes, microglia, and oligodendrocytes) had the most motif to gene links, while excitatory neurons had the greatest number of linked motifs per gene (Fig. 5B). Although cell types with higher numbers of nuclei exhibited some of the highest counts of motif-gene links, less abundant cell types like excitatory or inhibitory neurons displayed a comparable number of links showing the analysis was not skewed by cell number. 308 transcription factor motifs unique to one cell type were found in control samples, with the greatest number of unique motifs in excitatory neurons (Fig. 5C). Microglial transcription factor motifs had the highest number of motif linked genes (728) compared to other cell types (204.6 on average, Fig. S6B), suggesting increased regulatory complexity, potentially in response to environmental stimuli.

**Figure 5:**
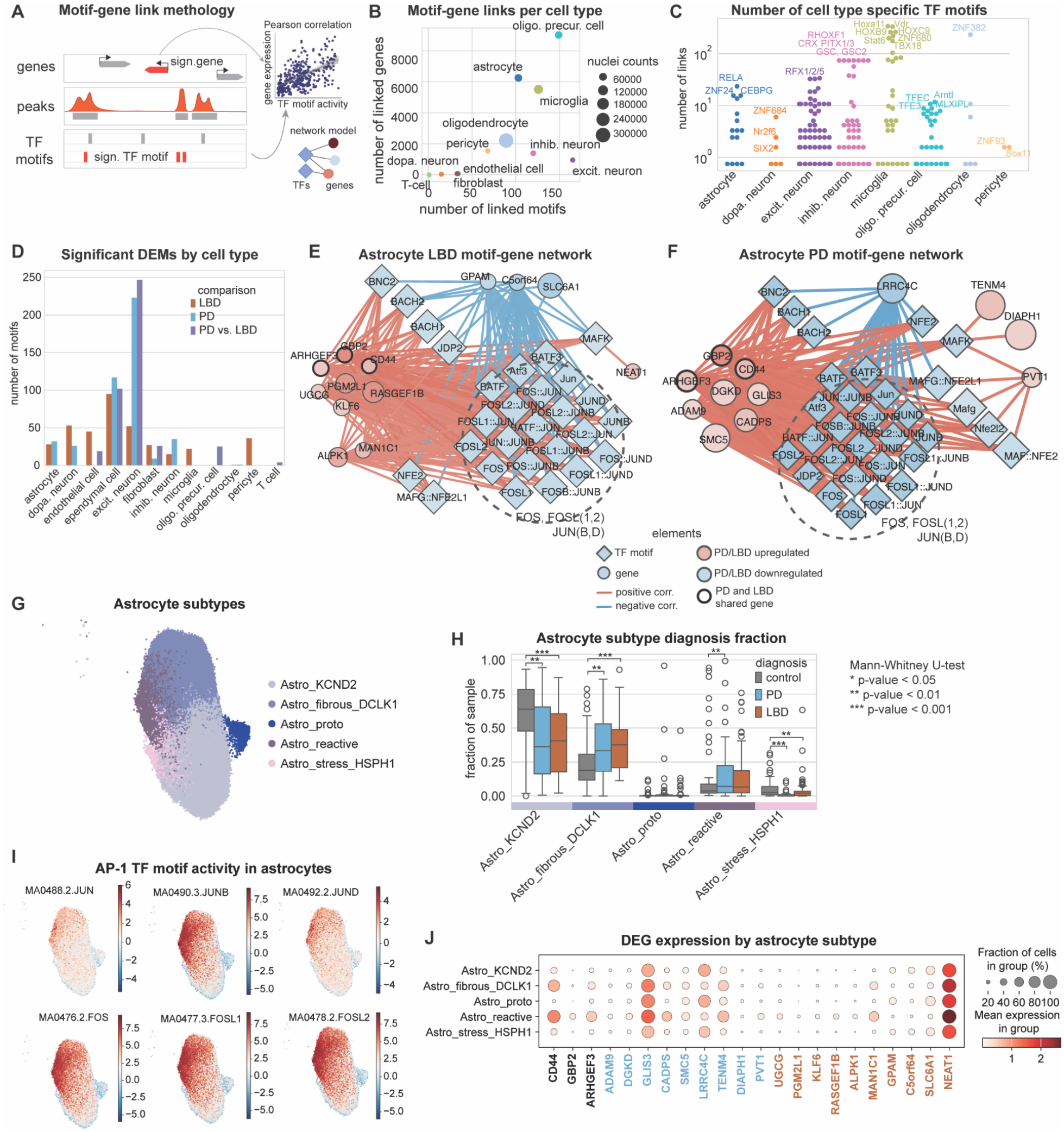
Changes in motif-gene links show a shift towards reactive astrocytes in PD and LBD. A) Schematic of linking gene expression and TF motif activity, where pseudobulked expression counts and motif accessibility are correlated. Significant connections are then fed into a network model of motif-gene links. B) Total number of linked motifs and total number of linked genes per cell type. Dot radius indicates the number of nuclei in each cell type. C) Total number of cell type specific motif-gene links. Motifs with the greatest number of links in each cell type are labeled. D) Number of differentially enriched motifs per cell type (x-axis) and diagnosis comparison (bar hue). E, F) Astrocyte motif-gene networks in LBD (E) and PD (F) showing differentially expressed genes (circles) and enriched motifs (diamonds), with edges representing positive (red) or negative (blue) motif-gene correlations. Circle hue and radius indicate log2 fold-change and adjusted p of gene expression changes, respectively. Differentially expressed genes that were found in both LBD and PD are highlighted with black ring. G) Astrocyte subtype UMAP clustering. H) Fraction of astrocyte subtypes by diagnosis, pseudobulked by donor. Differences in cell proportion by diagnosis were tested for statistical significance by Mann-Whitney U-test. I) UMAP representation of TF motif activity in astrocytes for FOS and JUN TF family members. J) Expression of all motif linked DEGs in the LBD and PD motif-gene network by astrocyte subtype. Black bolded genes were significant in both diagnoses, blue were specific to PD, and orange were specific to LBD.

To compare how TF motif accessibility is influenced by PD or LBD, differential enriched motif analysis was performed. Briefly, pseudobulked transcription activity scores were compared using the mixed linear models implemented in statsmodels (^47^). There were 1,240 total significant transcription factor motifs (adj. p < 0.05, log_2_ fold-change > 0.5) found across all cell types; 443 between control and PD, 373 between control and LBD, and 424 between PD and LBD (Fig. 5D, Table S4). The PD vs. LBD comparison revealed a surprising number of enriched TF motifs, given the few number of DEGs recovered (24 genes). Interestingly, the cell types with the largest number of changes had some of the lowest numbers of cells represented. Excitatory neurons (n=7,662), had the greatest number of enriched transcription factor motifs in the PD and PD vs. LBD conditions, while ependymal cells (n=2,616) had the greatest number in the LBD condition. The highest number of significantly enriched motifs unique to a single cell type were found in ependymal cells, dopaminergic neurons and excitatory neurons (Fig. S6C). However, none of these cell type specific motifs were correlated with any DEGs, indicating that changes in genome-wide motif accessibility do not always show a measurable downstream effect on gene expression.

The only cell type with significant correlations between DEGs and differentially enriched motifs were astrocytes. Motif-gene links were found between 28 motifs and 10 genes in LBD (Fig. 5E) and between 31 motifs and 34 genes in PD (Fig. 5F). Of these, 27 TF motifs and three genes were shared between diagnoses. Many of the motifs shared across diagnoses were for members of the Activator Protein complex 1 (AP-1); *JUN*, *JUNB*, *JUND*, *FOS*, *FOSL*, *FOSL1*, and heterodimer motifs of these TFs. Changes in expression and accessibility for these motifs have also previously been implicated in dopaminergic neuron degeneration ^48^ and axon regeneration ^49^ in mouse models. We determined if these motifs were related to a specific astrocyte state by first defining the subtypes within our data using previously reported marker genes ^5^ (Fig. S6D). One population of fibrous astrocytes (high GFAP expression; Astro-fibrous-DCLK1) and one population of protoplasmic astrocytes (low GFAP; Astro-proto) as well as multiple more specialized populations including Astro-reactive, and Astro-stress-HSPH, Astro-KCND2 were identified, however there were no clusters of Astro-fibrous-GRIA or Astro-LAMA subtypes (Fig. 5G). There were significant decreases in cell type proportions for Astro_KCND2 in both PD (p = 2.1×10^-3^) and LBD (p = 4.7×10^-4^), and for Astro_stress_HSPH1 in PD (p = 7.2×10^-6^) and LBD (p = 6.8×10^-3^) (Fig. 5H). There was also a significant increase in Astro_fibrous_DCLK1 in both diagnoses (PD p = 1.6×10^-3^, LBD p = 8.2×10^-7^), and a significant increase in Astro_reactive in PD (p = 3.4×10^-3^). The top five expressed genes in each subtype included five genes that were downregulated in both PD and LBD in the Astro-proto and Astro-KCND2 subtypes as well as two genes that were specifically downregulated in PD (CKB and RHOB) (Fig. S6E). Motif accessibility for members of the AP-1 complex were overlaid on the astrocyte UMAP to characterize the cell subtypes driving the enrichments (Fig. 5I). The JUN family motifs were particularly enriched in reactive astrocytes and showed a slight increase in fibrous_DCLK1 subtypes as well (Fig. 6SF). Plotting the expression of all DEGs in the motif gene networks for LBD and PD by astrocyte subtype revealed that most had higher expression in the Astro_reactive subtype than any other cluster (3/3 for DEGs that were in both PD and LBD, 7/9 for PD, and 7/10 for LBD)(Fig. 5J). Together, this shows an AP-1 associated transcriptional shift in astrocytes towards reactive subtypes, that may be a response to degeneration in the SN.

**Figure 6:**
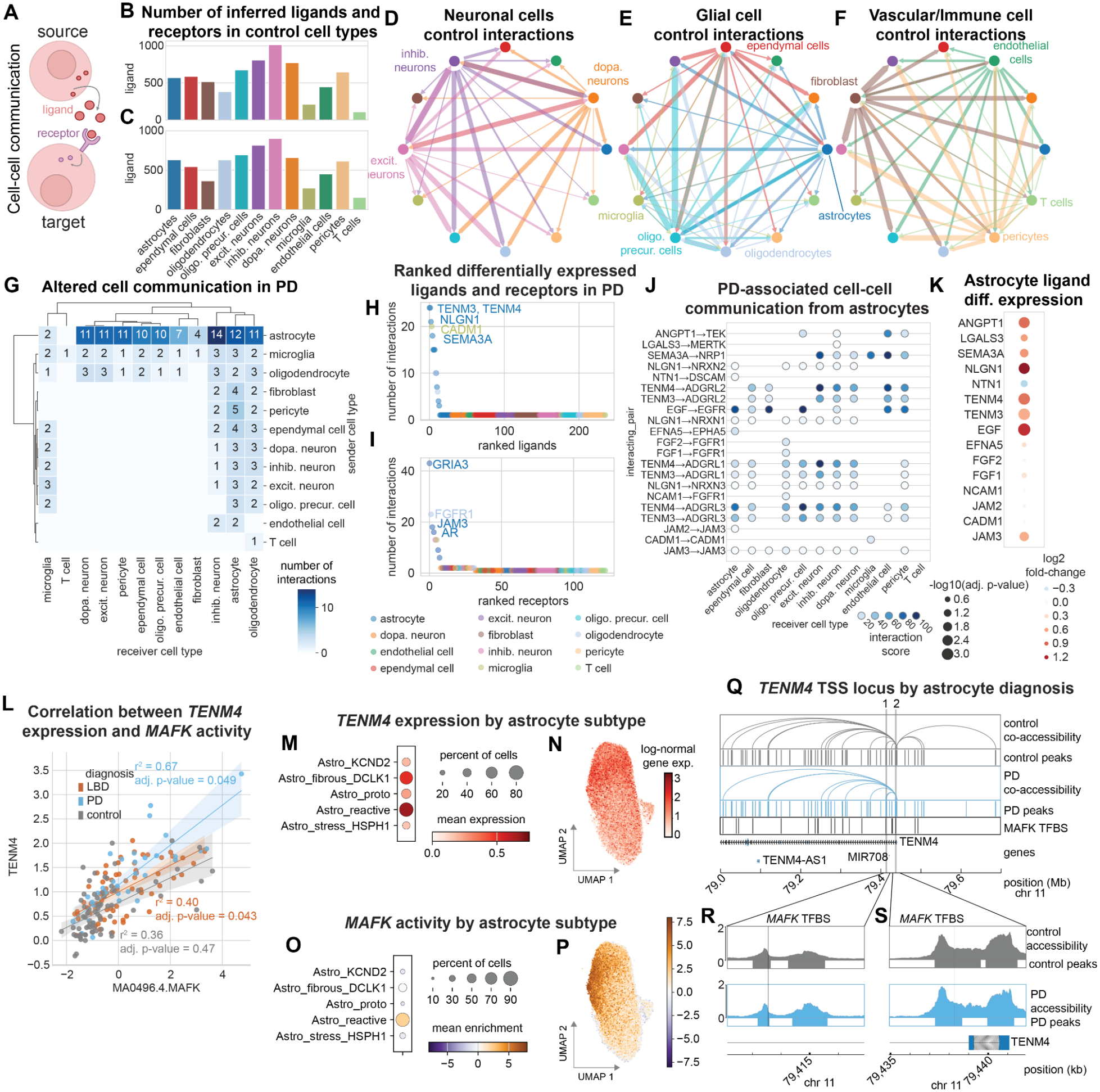
Disruption of cell-cell communication in highest astrocytes from PD donors. A) Schematic of cell-cell communication between ligand source (red) and target receptor (purple) cells. B, C) Number of cell-cell communication interactions, by cell type, by ligand source (B) and target receptor (C). D-F) Summary of connections originating in neuronal (D), glial (E), and vascular and immune (F) cell types, where circle color indicates the number of interactions originating from the respective cell type and line thickness indicating the number of interactions. G) Heatmap of significantly dysregulated interactions by sender (y-axis) and receiver (x-axis) cell types in PD. H) Ranked sender ligands (top) and target receptors (bottom), where the y-axis is the number of connections including ligand/receptor. Dot color indicates corresponding cell type. I) Interaction strength for astrocyte-originating interactions (y-axis) to target cell types (x-axis). Astrocyte ligand fold-change and adjusted p, from differential gene expression, indicated by adjacent dotplot hue (fold-change) and radius (adjusted p). J) Differential expression of the ligand in astrocytes for each altered interaction pair, hue represents log2(fold change) and radius shows -log10(adjusted p) K) Spearman correlation between *TENM4* gene expression and *MAFK* motif enrichment across control (gray), LBD (orange), and PD (blue) samples. L) *TENM4* gene expression across astrocyte subtypes and N) visualized on the astrocyte UMAP. O) *MAFK* motif enrichment across astrocyte subtypes and P) UMAP. Q) Chromatin accessibility at the *TENM4* locus in astrocytes from control and PD nuclei showing co-accessible peaks as arcs. Two peaks are highlighted by gray lines, labeled 1 and 2. Zoomed in view of accessibility of peak 1 (R) and peak 2 (S) in controls and PD with the predicted *MAFK* motifs marked by black lines.

### Cell-cell communication patterns and disruption in PD and LBD

To identify changes in cell-cell communication based on disease states we first used Cellphonedb (version 5.0.0) to characterize the baseline expression of 6,487 ligand-receptor pairs between all cell types across control samples (Fig. 6A). Neuronal cell types formed the most connections, with ligands originating from 1,004 inhibitory neurons, 797 excitatory neurons, and 746 dopaminergic neurons (Fig. 6B). The same pattern was observed in the number of predicted receptors, with 902 inhibitory, 815 excitatory, and 660 dopaminergic neuron receptors (Fig. 6C). T cells had the fewest overall predicted interactions, with 107 ligand and 154 receptor interactions. Ranking the total number of interactions demonstrated strong neuronal cross talk, with inhibitory neurons communicating with other inhibitory neurons over 137 interactions, 246 interactions with excitatory neurons (129 and 117 originating from inhibitory and excitatory neurons, respectively), and 211 interactions with dopaminergic neurons (106 and 105 originating from inhibitory and dopaminergic neurons, respectively, Fig. 6D). Among glial cells, oligodendrocytes precursor cells had the greatest number of connections with inhibitory neurons (201 interactions) and excitatory neurons (183 interactions, Fig. 6E). Among vascular/immune cells, pericytes had the greatest number of interactions with inhibitory neurons (155 interactions, Fig. 6F). In addition, the top 20 interactions originating by cell type were examined (Fig. S7A-L).

Finally, we looked at how PD and LBD alter cell-cell communication pathways. We found 482 PD- and 127 LBD-associated disruptions. In PD, the greatest changes in ligand expression were found in astrocytes, microglia, and oligodendrocytes, with receptor targets in oligodendrocytes, astrocytes, and inhibitory neurons (Fig. 6G). In LBD, the greatest source of disruption originated in dopaminergic neurons and astrocytes, while the astrocytes had the greatest receptor disruption (Fig. S7M). In PD, astrocyte ligands *TENM3*, *TENM4*, *NLGN1*, and *SEMA3A* were involved with the greatest number of interactions, while astrocyte receptors *GRIA3*, *JAM3*, and *AR* were found in the greatest number of interactions (Fig. 6H). LBD-disrupted interactions were led by the ligand *FLRT3* in dopaminergic neurons with the greatest number of interactions, and *EPHA5* in astrocytes for receptors (Fig. S7N,O).

Focusing on PD, we observed disrupted interactions between astrocyte sourced ligand in the teneurin transmembrane protein family (*TENM3* and *TENM4)* and the Adhesion G protein-coupled receptor/latrophilin family of receptors (ADGRL1-3) which are known to play a role in synapse development (Fig. 6I). Both *TENM3* and *TENM4* were significantly upregulated in PD astrocytes (Fig. 6J), and our prior motif-gene analysis also showed a correlation between *TENM4* expression and *MAFK* motif enrichment in PD (Fig. 5F). To characterize this relationship further, we plotted the Pearson correlation between *TENM4* gene expression and *MAFK* motif enrichment in astrocytes across each diagnosis group (Fig. 6K). This analysis showed strong correlation between genome-wide *MAFK* motif accessibility and *TENM4* expression in PD (r^2^ = 0.67, adj. p = 0.049), but not LBD (r^2^ = 0.40 adj. p = 0.043) or controls (r^2^ = 0.36, adj. p = 0.47).

Analysis of *TENM4* expression across astrocyte subtypes showed the clusters with the highest *TENM4* expression were Astro-fibrous-DCLK1 and Astro-reactive (Fig. 6M), which was further corroborated by visualization on the astrocyte UMAP (Fig. 6N). Within astrocytes, *MAFK* motif enrichment was even more specific to the Astro-reactive subtype (Fig. 6O, P). To explore the chromatin dynamics underlying this interaction, we evaluated chromatin accessibility at the *TENM4* locus in astrocytes across PD and control conditions. We identified many peaks that were co-accessible with the *TENM4* promoter. Two of these peaks in the first intron contained predicted *MAFK* motifs, nominating *cis*-regulatory elements that may be responsible for the increase of *TENM4* in reactive astrocytes in PD (Fig. 6R,S). Together, these multiomic findings delineate a cell-type-specific regulatory mechanism where *MAFK* dysregulation drives *TENM4* expression in reactive astrocytes, linking altered chromatin accessibility to Parkinson’s disease pathogenesis.

## Discussion

In this study we completed a large-scale single nuclei multiome analysis of *substantia nigra* in PD and LBD cases and neurologically unaffected controls. While multiple studies have reported changes in gene expression in the SN, the addition of chromatin accessibility data allowed for a more in depth analysis of cis-regulatory elements and intersection with GWAS variants. Here we have reported characterization of chromatin and gene relationships and identification of significant gene regulatory networks and overall molecular changes associated with these diseases in the SN. Chromatin accessibility data was used to characterize cell type specific accessibility and transcription factor motif enrichment, including evidence of cell type restricted TF footprints, across 12 major cell types. In this analysis we observed a set of about 19,000 chromatin peaks that were shared across all cell types, and determined that more than half of these peaks represented regions within 200bp of a predicted promoter region. In addition to these shared promoter peaks, we also found a subset of cell type specific promoter peaks that were highly correlated with gene expression including an alternate start site for *TNC* in astrocytes. Interestingly, *TNC* protein levels in blood have been proposed as a biomarker for Alzheimer’s Disease (AD) ^34^ and variants at the *TNC* locus have been identified as protein Quantitative Trait Loci (pQTL) in CSF of individuals with neurodegeneration ^50^ nominating this as potentially disease relevant locus for future study in astrocytes.

Integrating this paired single nuclei dataset with GWAS variants and previously published works, we also validated the presence of cell type restricted cis-regulatory elements at the *SNCA* ^40^ and *LRRK2 ^46^* loci. This work indicates that the combination of chromatin peaks, motif enrichment, and gene expression can be used to nominate specific genomic regions, variants, and transcription factors for experimental analysis. Additionally, combining these data with whole genome sequencing and GWAS variants may also help disentangle the genetic contribution to these complex neurodegenerative diseases.

Analysis of differentially expressed genes and differentially enriched motifs in PD and LBD pointed to glial cells, particularly astrocytes, and in combination with GWAS nominated genes, microglia, as the most affected cell types. There were few differences in DEGs between the two diagnoses (24), and nearly 500 genes were dysregulated in both indicating similar cellular responses to neurodegeneration. Reactive populations of microglia and astrocytes were increased in both diagnoses, with a stronger effect seen in PD. Additionally, many of the DEGs in these cell types were most highly expressed in the reactive subtypes. Further analysis of motif-gene correlation revealed the FOS and JUN families of TFs as drivers of differential gene expression in astrocytes, again showing higher DEG expression in reactive populations. Inferred cell-cell communication based on ligand and receptor gene expression showed 100s of signals in each category across all cell types. Layering DEG profiles on top of cell-cell communication predictions identified the majority of dysregulated ligands coming from astrocytes in PD, while there were few predicted changes in LBD. One of the inferred ligands, *TENM4*, has not been extensively studied in astrocytes but is known to be important in synapse development and oligodendrocyte differentiation. Rare coding variants in *TENM4* have also been identified in familial studies in Spain to cause autosomal dominant Essential Tremor 5 ^51^, and are suggested to increase risk of early onset PD in multiple studies in Asian populations ^52–54^. Our current study supports this possible role for *TENM4* in PD as it was also a member of a PD disrupted motif-gene network in astrocytes, and showed a strong correlation with *MAFK* motif enrichment, both of which were increased in reactive astrocyte populations. Based on this work we have nominated two peaks at the *TENM4* locus for future study in astrocytes.

One main aim of this study was to determine the differences in the molecular pathways affected in the SN in PD versus LBD brains. There were surprisingly few expression differences between the two diagnoses, with only 24 DEGs, however we identified hundreds of differences at the differential motif enrichment level. This suggests that the chromatin accessibility in PD and LBD may be responding to slightly different signals of neurodegeneration but the resulting transcriptomic signatures are overlapping. One explanation for this, could be the different genetic risk factors underlying each disease. As a result, there may be a set of disease specific signals that can be translationally targeted in future studies to slow or stop the progression of neurodegeneration in the SN. Overall, these results highlight the power of single nuclei multiome data to dissect the underlying molecular basis of neurodegeneration by bringing in genomic context to potential disease genes and allowing for better integration with GWAS results.

### Limitations

In order to increase the power of this study donor tissue was collected from nine different brain banks, and due different sampling by each bank cases and controls were not evenly distributed across each. It has been previously shown that brain banks can significantly influence transcriptomic outcomes due to differences in diagnosis, processing and storage conditions. As a result the unbalanced collection of cases and controls could introduce confounding factors to the analysis. To adjust for this added variability, brain bank was included as a covariate in each comparison. While there could be some undetected influence, we did not see any clusters that could be attributed to one or more unique brain bank sources except in neuronal clusters (Fig. S1Q).

Many of the relationships described here are based on correlations between gene expression and chromatin accessibility profiles. While some of the relationships have been previously investigated *in vitro*, this data gives an insight into the endogenous context in the human *substantia nigra* across 177 individual donors. These data provide the genome and transcriptome-wide landscape identifying multiple genes, pathways, and regulatory networks for further study, but does not detail a specific molecular mechanism underlying disease. There is room for follow up with experimental studies to better understand the causative variants, regions, and/or genes that lead to neurodegeneration in the SN. Despite these limitations, this rich data shows the value of paired gene expression and chromatin accessibility datasets and presents an in depth dissection of cell types in the SN and a comparison of PD and LBD at the molecular level.

## Methods

### Post-mortem tissue collection

Post-mortem brain samples were obtained from the Human Brain Collection Core (ZIC MH002903), the University of Michigan Brain Bank (IRB HUM00041576; National Institutes of Health grant P30AG072931) the New York Brain Bank at Columbia University (NIH grant 2P30AG066462, the Johns Hopkins Alzheimer’s Disease Research Center (National Institutes on Aging grant P50AG005146), the Mayo Clinic Brain Bank (IRB 25-007490), and the NIH NeuroBioBank. The NIH NeuroBioBank set included samples from the University of Maryland Brain and Tissue Bank (IRB HM-HP-00042077), Harvard Brain Tissue Resource Center (IRB 2015P002028), the Human Brain and Spinal Fluid Resource Center managed by Sepulveda Research Corporation (IRB PCC#: 2015-060672, VA Project #: 0002), the University of Miami Brain Endowment Bank (IRB 19920358 (CR0001775)), the Mount Sinai NIH Brain Tissue Resource (IRB HAR-13-059), and Brain Tissue Donation Program at the University of Pittsburgh (IRB REN14120157/IRB981146). All samples were consented by the donor or next of kin for general research use, and all donors were de-identified prior to distribution. Individual level data are available in supplementary table 1. Post-mortem human tissue research at the National Institutes of Health is categorized as non-human subjects research and does not require additional IRB oversight. Age at death, sex, post-mortem interval, brain bank, and pathological diagnosis were used as covariates in each analysis.

### Single nuclei isolation from human substantia nigra

We used a multiome optimized homogenization protocol based on previous methods ^55–57^ similar to our published work in prefrontal cortex ^15^. This protocol was adjusted for the *substantia nigra* by increasing the input tissue to 50-60mg for homogenization with a dounce homogenizer in Lysis Buffer 1 (10mM Tris-HCl (Sigma-Aldrich, T2194-1L), 10mM NaCl (Sigma-Aldrich, 5922C-500ML), 3mM MgCl2 (Sigma-Aldrich, M1028-100ML), 0.1% Nonidet P40 Substitute/IGEPAL CA-630 (Sigma-Aldrich, I8896-50ML), 1mM DTT (Sigma-Aldrich, 646563-10X.5ML) and 1U/ul RNase inhibitors (Sigma-Aldrich, 03335402001)). Samples were kept cold at all times, incubation steps were completed on ice, and spins were done at 4°C. Homogenate was incubated for 4 minutes then neutralized with Wash Buffer (10mM Tris-HCl, 10mM NaCl, 3mM MgCl2, 1% Bovine Serum Albumin (Miltenyi Biotec, 130-091-376), 0.1% Tween-20 (BioRad, 1610781), 1mM DTT). Large debris and cell clumps were removed by passing the suspension through a 70um Flowmi Cell Strainer. After lysis, nuclei were collected by centrifugation through a sucrose cushion gradient (2M Nuclei PURE 2M Sucrose Cushion Solution (Sigma-Aldrich, NUC201-1KT, S9308-475ML), Nuclei PURE Sucrose Cushion Solution (S9058-120ML)). The nuclei suspension and Sucrose Cushion were centrifuged at 16049 x g for 45 minutes at 4°C in a swinging bucket rotor. Myelin and debris were removed, and nuclei were resuspended in Wash Buffer. Suspensions were passed through a 40um Flowmi Cell Strainer, and aliquots were combined and centrifuged at 500 x g for 5 minutes at 4°C in a fixed angle rotor. The cell pellet was resuspended in of 0.1x Lysis Buffer 2 (10mM Tris-HCl, 10mM NaCl, 3mM MgCl2, 1% Bovine Serum Albumin, 0.1% Nonidet P40 Substitute/IGEPAL CA-630, 0.01% Digitonin (Invitrogen, BN20061)) and incubated for two minutes to permeabilize nuclei. The reaction was stopped by adding wash buffer, and nuclei were pelleted at 500 x g for 5 minutes at 4°C. The pellet was resuspended in PBS (1x PBS, Bovine Serum Albumin (Miltenyi Biotec, 130-091-376), 1U/ul RNase inhibitor (Sigma-Aldrich, 03335402001)) and counted using the Nuclei AO/PI program on the Denovix CellDrop Automated Cell Counter. The nuclei suspension was centrifuged at 500 x g for 5 minutes at 4°C, and the final nuclei pellet was resuspended in chilled Diluted Nuclei Buffer (1x Nuclei buffer 20x (10x Genomics, 2000207), 1mM DTT, 1U/uL RNase inhibitor) for a concentration of 6000 nuclei/uL.

### Single nuclei multiome library preparation and sequencing

The resulting nuclei were then prepared using the 10x Genomics Single Cell Multiome ATAC + Gene Expression kit (10x Genomics, 1000283) and loaded on Single Cell Chip J for targeted recovery of 10,000 nuclei. Single nuclei chromatin accessibility and gene expression libraries were constructed as directed in the user guide (10x Genomics, CG000338 Rev. E). All libraries were quantified with Qubit dsDNA HS reagents (Invitrogen, Q33231). The average fragment size was determined using DNA D5000 screentape analysis (Agilent Technologies, 5067-5589, 5067-5588). Chromatin accessibility library region selection was between 100 and 1000 bp to determine the average fragment size. Gene expression library peak size was between 250-1500 bp with an average of 467bp. Gene expression libraries were sequenced in batches of 40 on 3 lanes of a NovaSeq6000 S4 flow cell (150PE) (Psomagen, Rockville, MD) aiming for 20,000 reads per cell. Chromatin accessibility libraries were sequenced on 2 NovaSeq6000 S2 flow cells (50PE) aiming for at least 25,000 reads per cell. Samples were demultiplexed and fastqs generated using Cell Ranger-ARC mkfastq (v2.0.2). The resulting fastqs were aligned to the genome (chromatin accessibility, reference vhg38) or transcriptome (gene expression, reference vGRCh38-2020-A) and multiome counts tables were generated using Cell Ranger ARC count (v2.0.2). This resulted in a RNA transcript count table and ATAC fragment count table for each sample.

### Analysis pipeline

We used an snMultiome pipeline previously developed for processing the 10X.h5 and fragment.tsv files for each sequenced sample ^15^. The full pipeline was built within the scverse ^58^, where data are stored in the AnnData objects. Furthermore, this pipeline primarily used the packages of Scanpy (version 1.10.3) ^59^, snapATAC2 (version 2.7.1) ^60^, and scVI (version 1.2.0) ^61^, and can be found at https://github.com/NIH-CARD/scMAVERICS.

### Pipeline for processing and QC

To correct for ambient RNA, CellBender (version 0.3.2) ^62^ was run on the unfiltered RNA transcript table, resulting in a filtered nuclei by gene h5 file ^62^. The resulting h5 files were preprocessed for gene expression with one sample per file. Cells were filtered to keep only those with <15% mitochondrial reads, <10% ribosomal reads, a doublet score of <0.15 ^63^, and at least 250 genes. Chromatin accessibility fragments files were pre-filtered by the cells passing gene expression thresholds, and was additionally refined to include cells with a minimum of 500 fragments and a Transcription Start Site Enrichment score (TSSE) of at least 2.5 ^60^, followed by conversion into nuclei by fragment h5ad files. Using the filtered objects, RNA gene counts were normalized to counts per million (cpm), and log-transformed (log1p). ATAC fragments were binned into 500-bp regions, for consistent variables across samples.

### Multi-dimensional scaling

Gene expression and chromatin accessibility dimensionality reductions were performed independently due to the differences in gene and peak distributions (poisson for gene expression, negative-binomial for chromatin accessibility). For gene expression, the highest variable 5,000 genes, inferred via the method *scanpy.pp.highly_variable_genes,* were used for modeling within scVI, taking into account batch correction (version 1.2.1) ^61^. scVI ran for 561 epochs, stopping when the elbo-validation metric stopped improving. Nearest-neighbors were then calculated from the resulting nuclei-by-latent space matrix, which was then used to calculate the Uniform Maniform Approximation and Projection (UMAP). Leiden clustering was used to partition the UMAP for downstream analysis with the iGraph package (version 0.11.8) ^64^.

Dimensionality reduction was similarly performed on the chromatin accessibility modality using spectral embedding of the top 100,000 highly variable peaks, implemented in snapATAC2 (version 2.7.1) ^60^. Mutual nearest neighbor correction was implemented on the resulting embedded space, then both UMAP and Leiden clustering were performed.

Multimodal dimensionality reduction was computed by using nearest neighbors from the above gene expression and chromatin accessibility modalities to form weighted nearest neighbors (WNN) via Muon (v0.1.7) ^65^. WNN was then used to compute the final multimodal UMAP.

### Cell typing and cluster-specific QC

Over-representation analysis was performed on all cells using a curated list of genes as cell type markers. Analysis was implemented using the package decoupler (version 1.8.0) ^66^, where Leiden clusters were assigned cell types by ranking the likelihood of a cluster belonging to each cell type, based on the individual cell type over-representation scores. A second round of quality control was then performed. First, the median doublet score was calculated ^63^ per leiden cluster, where clusters with a median value greater than 0.05 were removed. Second, the distribution of genes per nuclei for each cell type was used to determine a cell type-specific minimum gene threshold using a gaussian kernel density estimate. A second round of multi-dimensional scaling was performed on the cluster-specific QC-filtered gene expression data. The cell type for each cell-barcode was then transferred from the RNA AnnData object to the ATAC object.

### Cell type fractions by diagnosis

Total number of QC-passing nuclei were summed over cell type and donor sample diagnosis. These values were normalized by the total number of nuclei per donor sample, resulting in the cell type fraction by sample donor. Differences in cell type fraction were compared between diagnosis states by Mann-Whitney U-test.

### Identification of differentially expressed genes

For each cell type, data was pseudobulked for RNA transcript counts for each cell type and divided by age and diagnosis (Fig. S8A). Principal component analysis was computed on the pseudobulked dataset, and significance of covariate loadings revealed cell type as the primary effector on loading (Fig. S8B-D). Differential expression was then calculated using a

Limma-voom framework, implemented in Dreampy ^41^, a python implementation of dreamlet ^67^. Age and sex were used as fixed-effect covariates, while batch and brain bank were included as random-effect covariates. P-values calculated for each differentially expressed gene were corrected for multiple testing by the Benjamini-Hochberg method. Genes were determined to be significantly enriched by having an adjusted p-value greater than 0.05 and an absolute log fold-change value greater than 0.5.

### Identification of differentially enriched motifs

Accessibility was contrasted between either PD or LBD and the control populations in each cell type through a mixed linear model in Statsmodels (version 0.4.12) ^47^. TF motif activity was pseudobulked by sample and cell type. Comparisons between control and PD/LBD, or between PD and LBD, were performed on each cell type, with age and sex included as a covariate. Batch and brain bank were treated as random effects. P-values calculated for each differentially accessible region were corrected for multiple testing by the Benjamini-Hochberg method. Peaks were determined to be significantly enriched by having a p-value greater than 0.05 and an absolute log fold-change value greater than 0.5.

### Motif analysis

TF motif activity was calculated using pychromVAR (version 0.0.4) ^68^ using the 2024 JASPAR TF binding profile database (version 2024) ^69^.

### Pathway analysis

Enriched pathways by cell type were investigated using the Genomic Regions Enrichment of Annotations Tool (GREAT) ^33^, where cell type specific peaks were compared against all other peaks. Hypergeometric test false-discovery rate p-value and percent peak-associated genes overlapping with term genes were returned from this analysis.

### Network based analysis

Network graphs of significantly up- or downregulated genes were constructed with Cytoscape (version 3.10.3) ^70^. DEGs were computed using putative protein interactions in StringDB (version 12.0) ^71^. DEG adjusted p-values and fold-changes were visualized by node color and size, respectively.

### Cell-cell communication analysis

The package CellPhoneDB version 5 ^72^ was used to infer cell-cell communication. This was performed in either only control samples or comparing PD/LBD DEGs. Magnitudes of each interaction were calculated by likelihood ratio test for each cell type’s ligand or receptor enrichment, relative to other cell types in the control dataset. The adjusted p-value of each interaction is calculated based on the contrast of interaction means of other cell-cell interactions.

### Gene-motif correlation

Pearson correlation (scipy version 1.17.1) ^73^ was calculated between all pseudobulked genes and TF motifs per cell type and donor sample diagnosis. Correlations with an r^2^ > 0.5 and an adjusted p-value < 0.05 were used for downstream analysis. Differentially expressed genes and differentially enriched motifs were used to filter results to identify diagnosis-associated linkages.

### Data Availability and Code

Processed snRNAseq and snATACseq data is available via controlled access for research use on Zenodo (https://doi.org/10.5281/zenodo.24947733). Raw sequencing files are available on dbGaP under accession number phs004586.v1.p1. Code for this study is available on GitHub (https://github.com/NIH-CARD/scMAVERICS/tree/SN). The parameters and analysis for this study are stored as on the SN branch while a more general version is maintained on the main branch for other studies.

## Supporting information

Supplemental Table 5: Cell cell communication results

Supplemental Table 3: Gene-motif correlations

Supplemental Table 4: Significant differentially enriched motifs

Supplemental Table 2: Significant differentially expressed genes

Supplemental Table 1: Donor and batch information

## Acknowledgements

This research was supported in part by the Intramural Research Program of the National Institutes of Health (NIH). The contributions of the NIH authors are considered Works of the United States Government. The findings and conclusions presented in this paper are those of the authors and do not necessarily reflect the views of the NIH or the U.S. Department of Health and Human Services. This work utilized the computational resources of the NIH STRIDES Initiative (https://cloud.nih.gov) through the Other Transaction agreement - Google Cloud Platform: OT2OD027060. This work utilized the computational resources of the NIH HPC Biowulf cluster (http://hpc.nih.gov).

We thank individuals and family members who donated and consented to the use of post-mortem tissue. The authors thank Sami Barmada, Matthew Perkins, Katrina Tardiff at the Michigan Brain Bank and Alzheimer’s Disease Research Center ADRC for the use of their resources. The Mayo Clinic Brain Bank is a human brain tissue biorepository dedicated to advancing research on neurodegenerative diseases. The program operates under Mayo Clinic Institutional Review Board approval (IRB #25-007490). All tissue donations were obtained with informed consent from next of kin or legally authorized representatives and in accordance with applicable laws and ethical standards, including the Declaration of Helsinki and the Uniform Anatomical Gift Act. All specimens and associated data were de-identified prior to research to protect donor privacy and honor the generosity of donors and collaborating brain donation programs. Co-directed by Dr. Dennis W. Dickson and Dr. Melissa E. Murray, the Mayo Clinic Brain Bank provides high-quality biospecimens and neuropathologic expertise to qualified investigators nationally and internationally. We gratefully acknowledge the study staff, investigators, collaborating brain donation programs, and, most importantly, the donors and their families, whose generosity and commitment make this research possible.

Some authors’ participation in this project was part of a competitive contract awarded to DataTecnica LLC by the National Institutes of Health to support open science research. M.A.N. also owns stock in Character Bio Inc. and Neuron23 Inc. Neuron23 has filed a patent related to patient selection related to precision medicine and clinical trial enrollment for LRRK2 inhibitors (Application PCT/US2024/028704). 10x Genomics reagents were supplied as part of a collaborative agreement between the Center for Alzheimer’s and Related Dementias and 10x Genomics.

## Author contributions

A.C. - Formal Analysis, Software, Visualization, Writing - Original Draft

R.Y.J - Software, Writing - Review & Editing

C.A.W. - Formal Analysis, Data Curation, Writing - Review & Editing

S.B. - Methodology, Investigation, Writing - Review & Editing

F.H. - Methodology, Investigation, Writing - Review & Editing

P.K.A. - Resources, Investigation, Writing - Review & Editing

K.A. - Project Administration, Resources, Writing - Review & Editing

A.T. - Resources, Writing - Review & Editing

D.W.D. - Resources, Writing - Review & Editing

S.J.B - Resources, Writing - Review & Editing

S.M. - Resources, Funding Acquisition, Writing - Review & Editing

M.A.N. - Supervision, Funding Acquisition, Writing - Review & Editing

A.B.S. - Conceptualization, Funding Acquisition, Writing - Review & Editing

M.R.C. - Supervision, Resources, Writing - Review & Editing

X.R. - Conceptualization, Supervision, Investigation, Visualization, Writing - Original Draft

## Supplementary Information

Supplemental Table 1: Donor and batch information Supplemental

Supplemental Table 2: Significant differentially expressed genes

Supplemental Table 3: Gene-motif correlations

Supplemental Table 4: Significant differentially enriched motifs

Supplemental Table 5: Cell cell communication results

