## Supplemental Figures for "Paired single nucleus multiome analysis identifies disrupted *cis*-regulatory networks in the *substantia nigra* of donors with Parkinson’s Disease and Lewy Body Dementia"

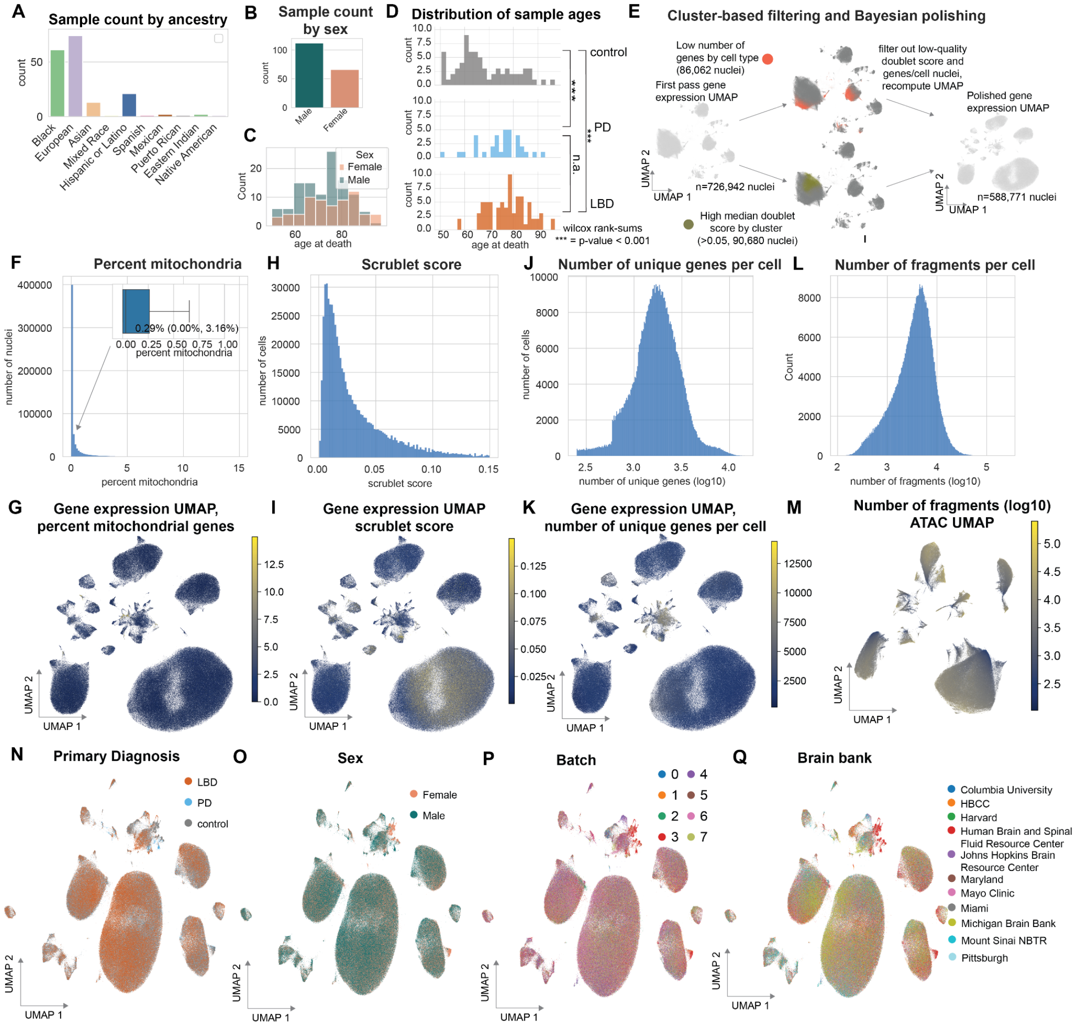


### Figure S1: Sample quality control

A) Count by ancestry of donors. B) Count by sex, male are green, female are orange. C) Count of donors split by age at death and sex. D) Age at death split by diagnosis category, neurotypical controls are gray, Parkinson’s disease is blue, and Lewy Body Dementia is Orange. E) Schematic describing cluster based filtering to remove cells with low gene number and high median doublet score. F) Histogram showing the percent of mitochondrial reads per nucleus. G) Gene expression UMAP colored by mitochondrial reads per nucleus, blue is low and yellow is high. H) Histogram showing the distribution of scrublet score by nucleus. I) Gene expression UMAP colored by scrublet score, blue is low, yellow is high. J) Histogram for the number of unique genes per nucleus. K) Gene expression UMAP colored by unique genes per nuclei darker blue is lower, yellow is higher. L) Distribution of number of ATAC fragments per nucleus. M)

Chromatin accessibility UMAP with nuclei colored by the log10 of the fragment number, dark blue is lower, yellow is higher. N-Q) WNN UMAP colored by diagnosis (N), sex (O), batch (P), or brain bank (Q).

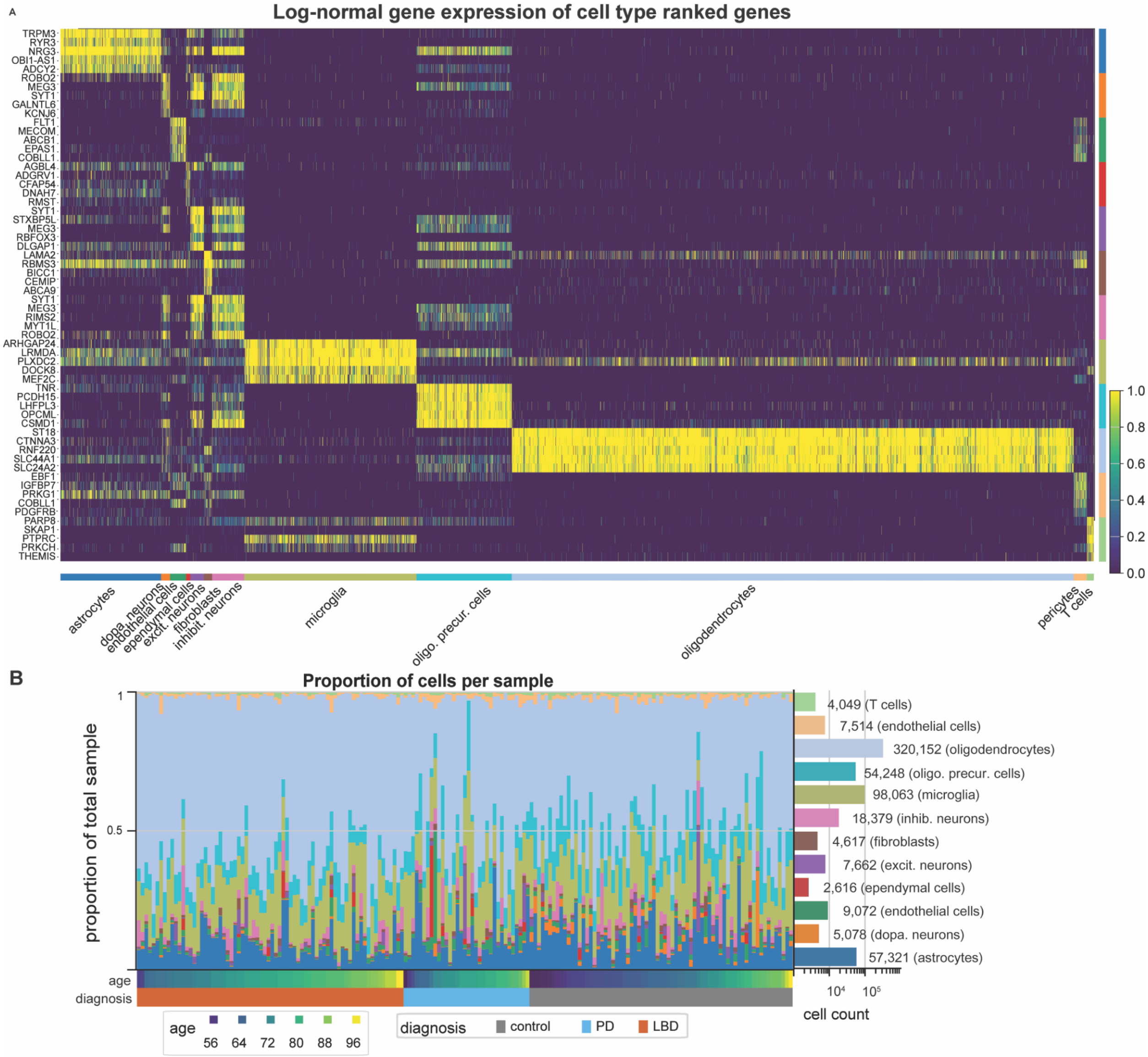


### Figure S2: Characterization of cell types across samples

A) Top five expressed genes by each cell type, with log-normalized gene expression is expressed by gene (y-axis) by sub-sampling of cell types (x-axis). Ranking was performed using Wilcoxon rank-sum test. B) Proportion of cell types by sample, stratified by cell type. Total number of cells per cell type shown on the right.

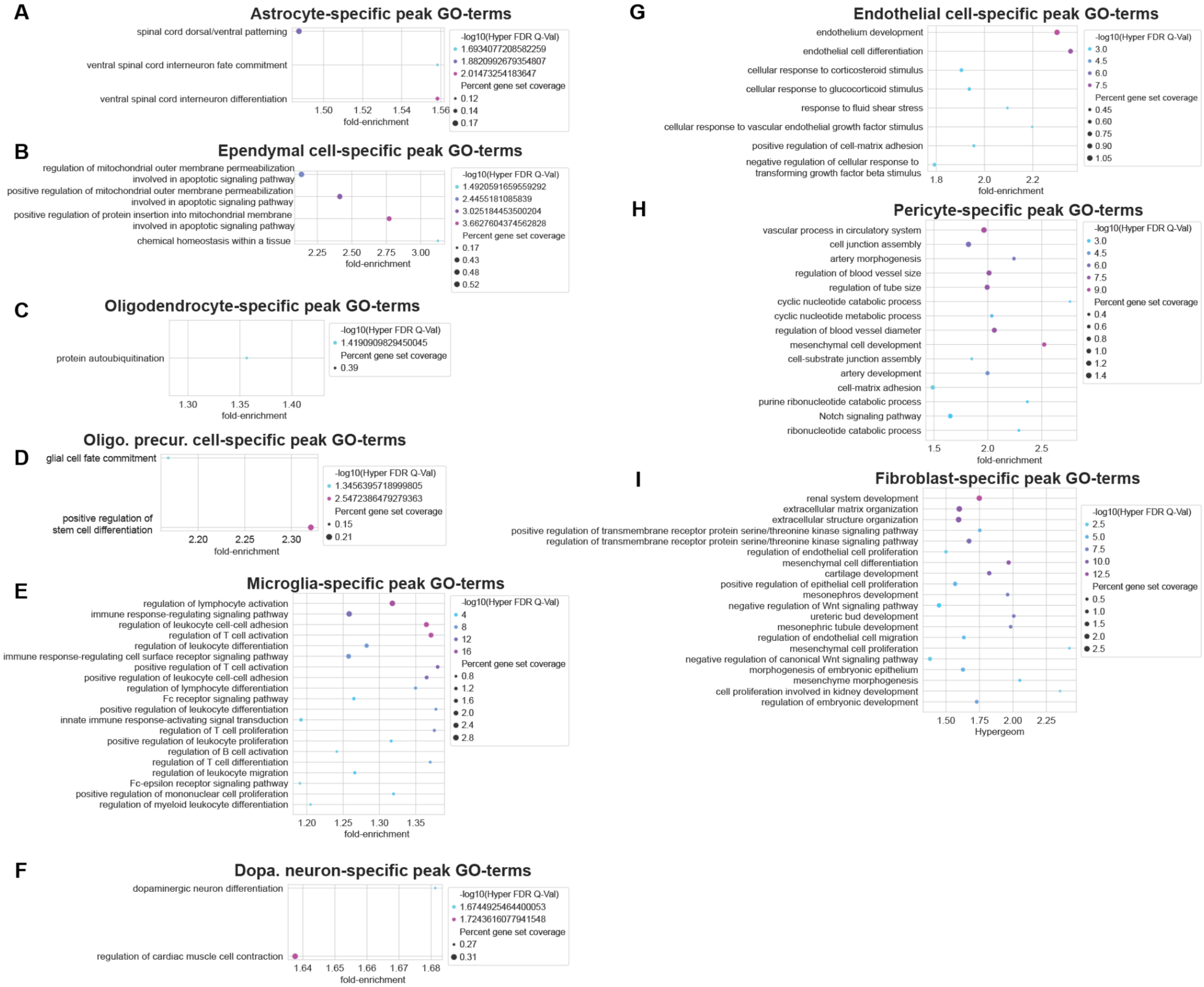


### Figure S3: Genomic Regions Enrichment of Annotations Tool enrichments for cell type specific peaks

A-I) Top GREAT gene ontology terms by astrocyte (A), ependymal (B), oligodendrocyte (C), oligodendrocyte precursor cells (D), microglia (E), dopaminergic neurons (F), endothelial (G), pericyte (H), or fibroblast (I) cell types. Enrichment is plotted along the y-axis for each gene ontology term (y-axis), where the hypergeometric test false-discovery rate p-value and percent peak-associated genes overlapping with term gene set are illustrated by respective hue and point size.

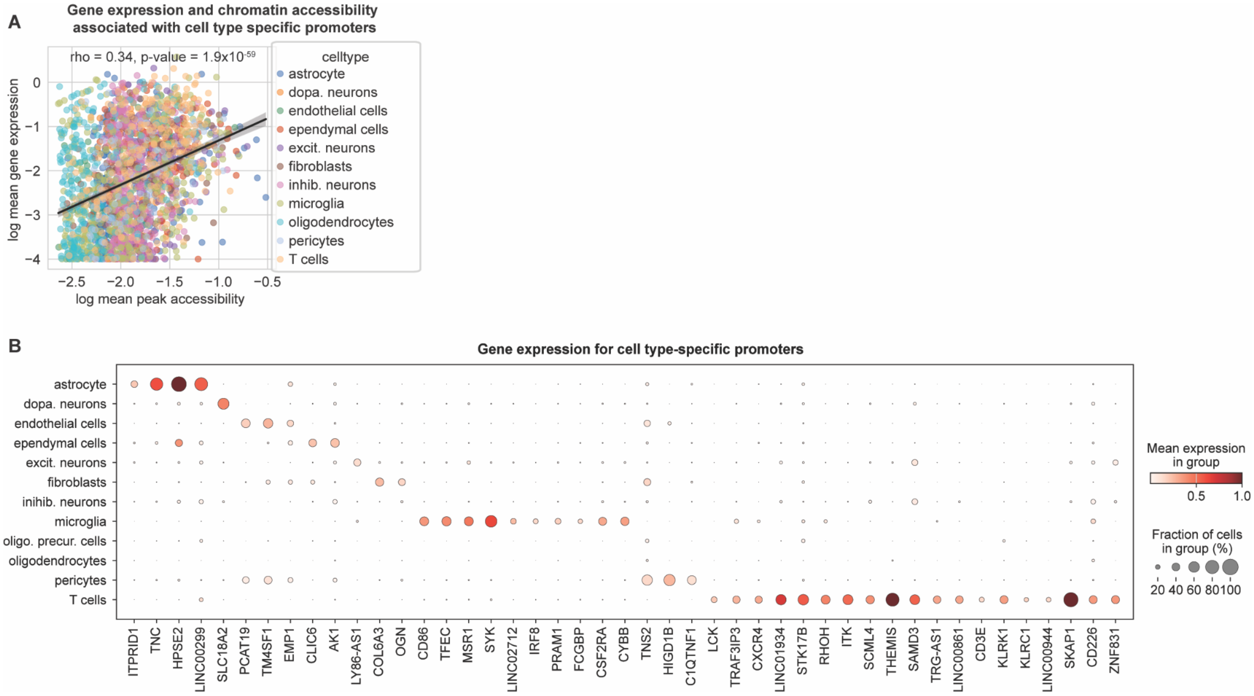


### Figure S4: Changes in gene expression and chromatin accessibility associated with contrasted diagnoses

A) Pearson correlation between gene expression and chromatin accessibility at gene promoter, across all cell types. B) Gene expression of genes uniquely expressed in given cell type, dot radius indicates percent of cells expressing gene, dot hue intensity indicates mean log-normalized gene expression.

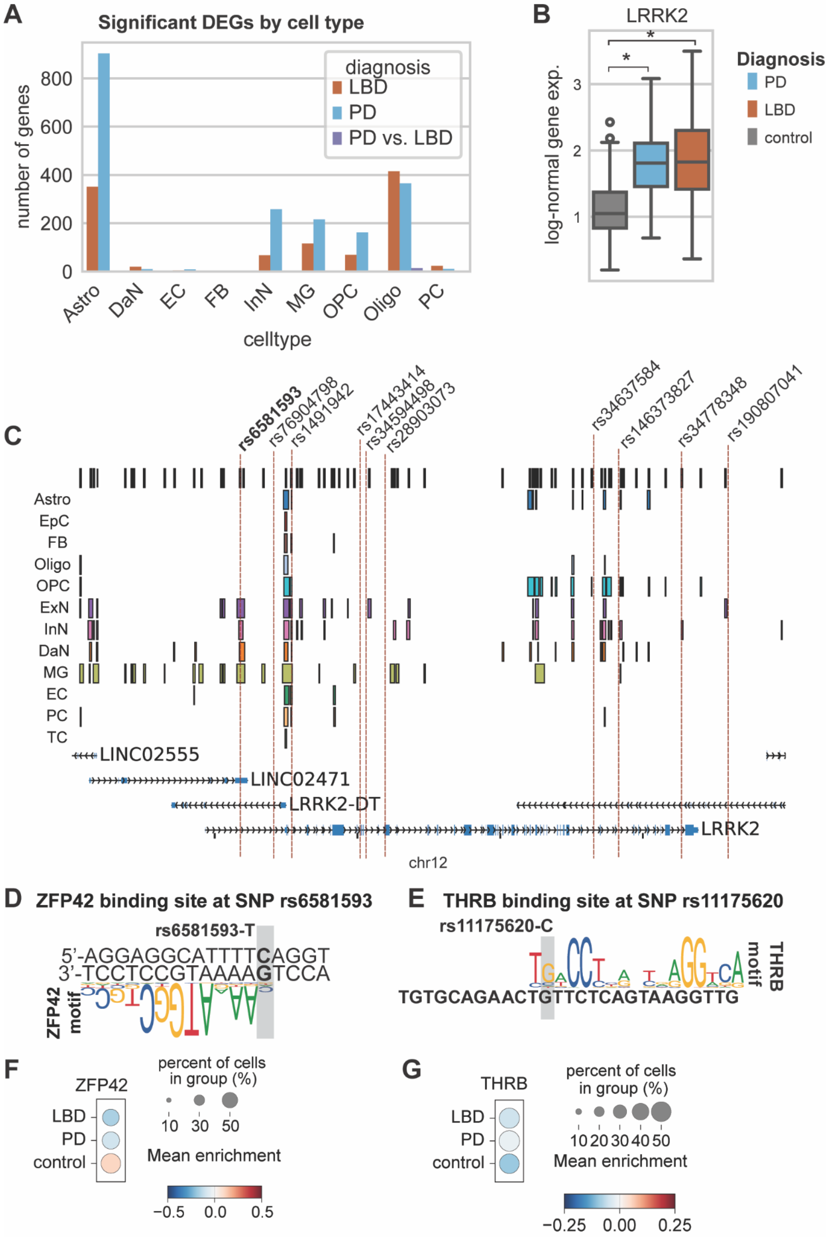


Figure S5. Differential expression by cell type

A) Significant differentially expressed genes split by cell type and diagnosis, orange is LBD, blue is PD, and purple is PD vs. LBD. No DEGs were identified in ExN, T cells, or EpC. B) Box plot of log-normalized LRRK2 expression for each diagnosis relative to control (* $p<0.05$). C) *LRRK2* locus plot across all cell types with GWAS variants at the top and each cell type having colored bars showing chromatin accessible regions. D) Zoomed in plot of a ZFP42 motif overlapping GWAS SNPs rs6581593-(C/T). E) Zoomed in locus plot showing THRB motif overlapping rs11175620-(G/C). F) Microglia TF enrichment of *ZFP42* across diagnosis states. G) *THRB* motif enrichment in microglia across diagnosis states.

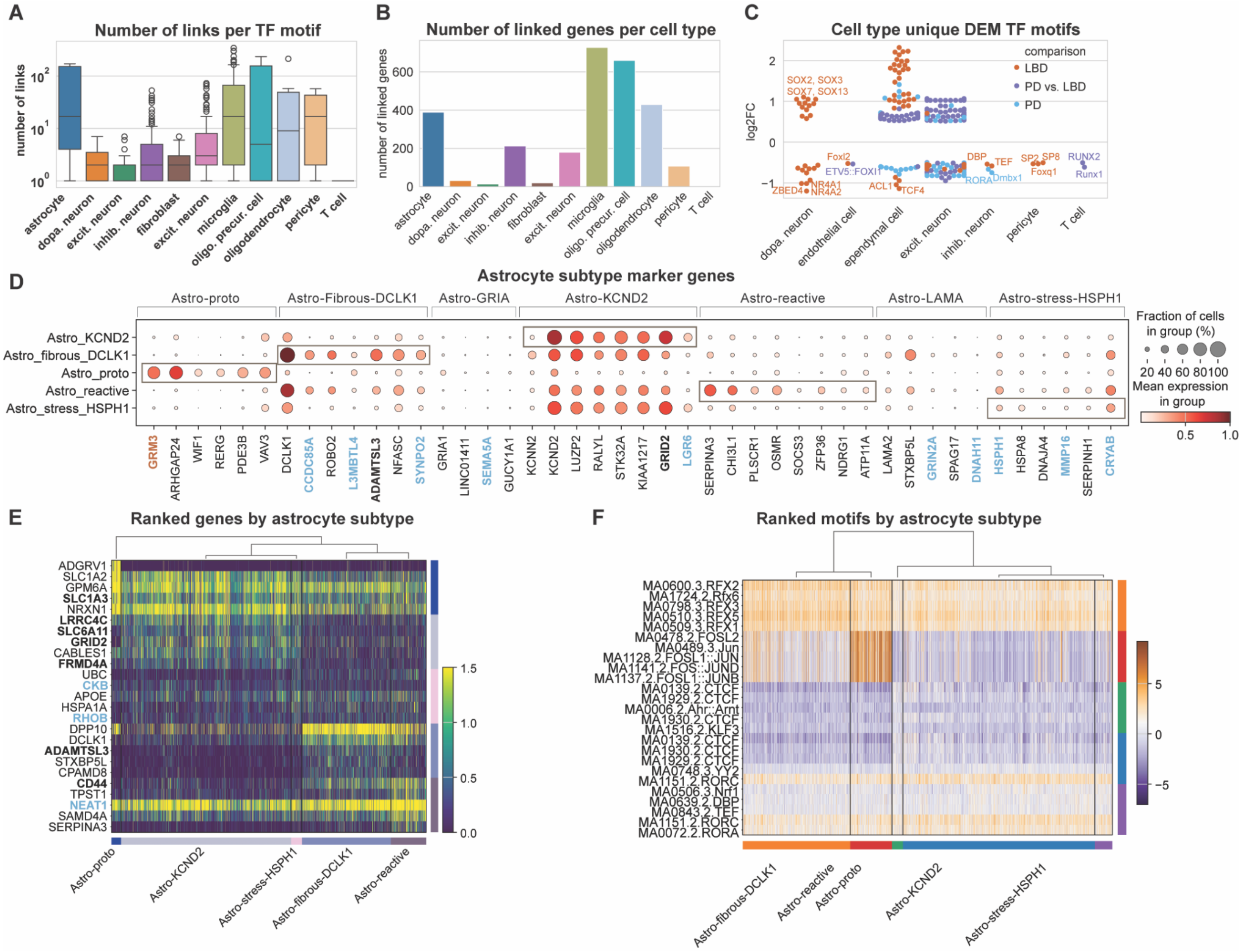


### Figure S6: Summary of gene-motif linkages

A) Boxplot of the number of control sample motif-gene links, per TF motif, for each cell type. B) Barplot of the total number of genes linked to TF motifs in control samples, per cell type. C) Log2 fold-change of significant TF motifs unique to each cell type in PD (blue), LBD (orange), or PD vs. LBD (purple). D) Log normalized expression for genes used to determine astrocyte subtypes. Dot radius indicates the fraction of nuclei expressing each gene and the dot hue indicates the average expression. Boxes indicate the subtypes that were identified. Bolded text indicates DEG in both diagnoses, blue text indicates the gene was a DEG only in PD, orange text indicates differential expression only in LBD. E) Top 5 expressed genes in each subtype, bolded genes were DEGs in both PD and LBD, blue genes were DEGs in only PD. F) Ranked TF motif enrichment across astrocyte subtypes.

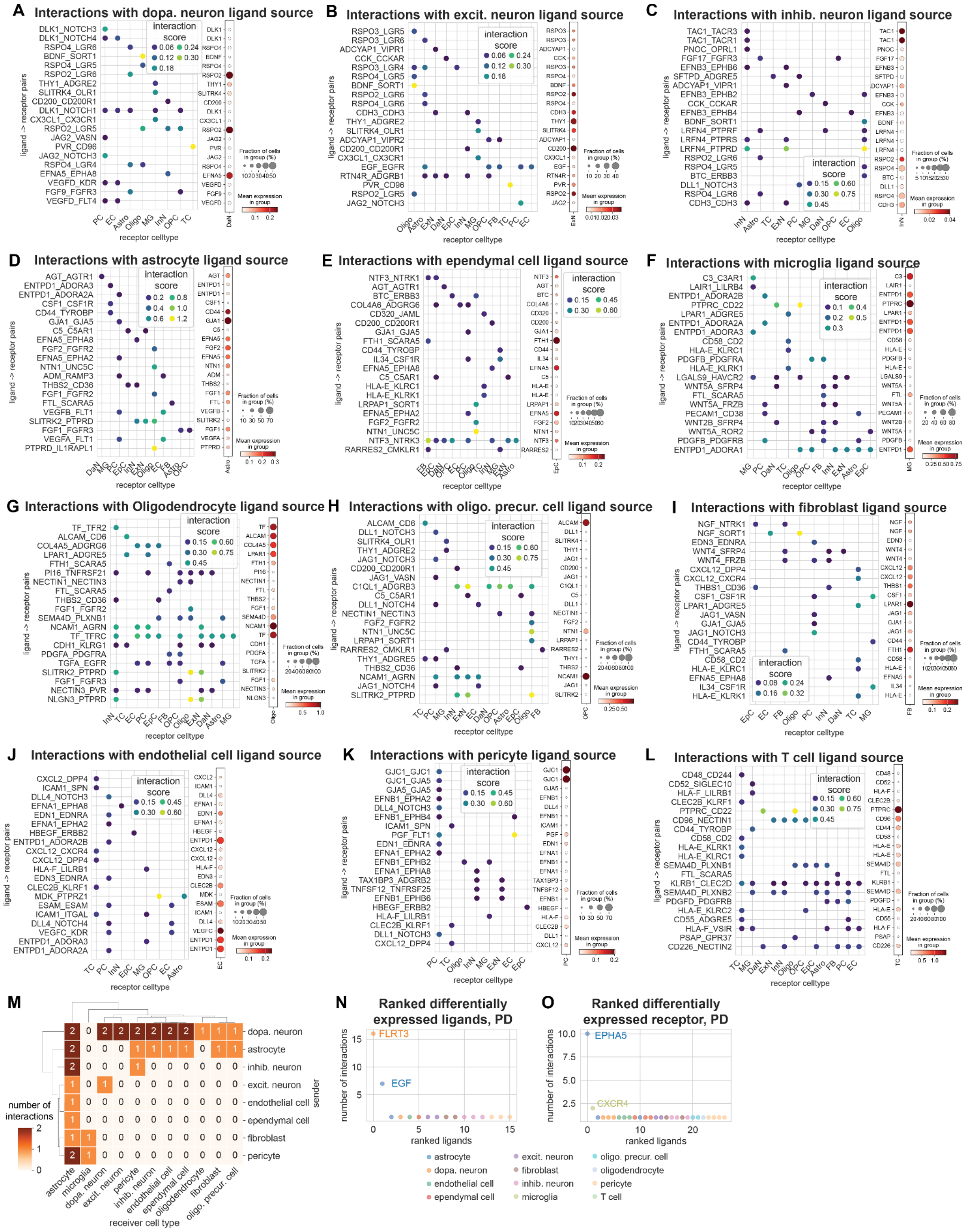


Figure S7: Top 20 cell-cell communication by cell type

A-L) Top 20 cell-cell communication by ligand source for each cell type. Mean expression of each ligand is shown for each cell type where hue intensity indicates level. M) Heatmap of the number of significantly dysregulated interactions by sender (y-axis) and receiver (x-axis) cell types in LBD. N, O) Ranked sender ligands (N) and target receptors (O), where the y-axis is the number of connections including ligand/receptor. Dot color indicates corresponding cell type.

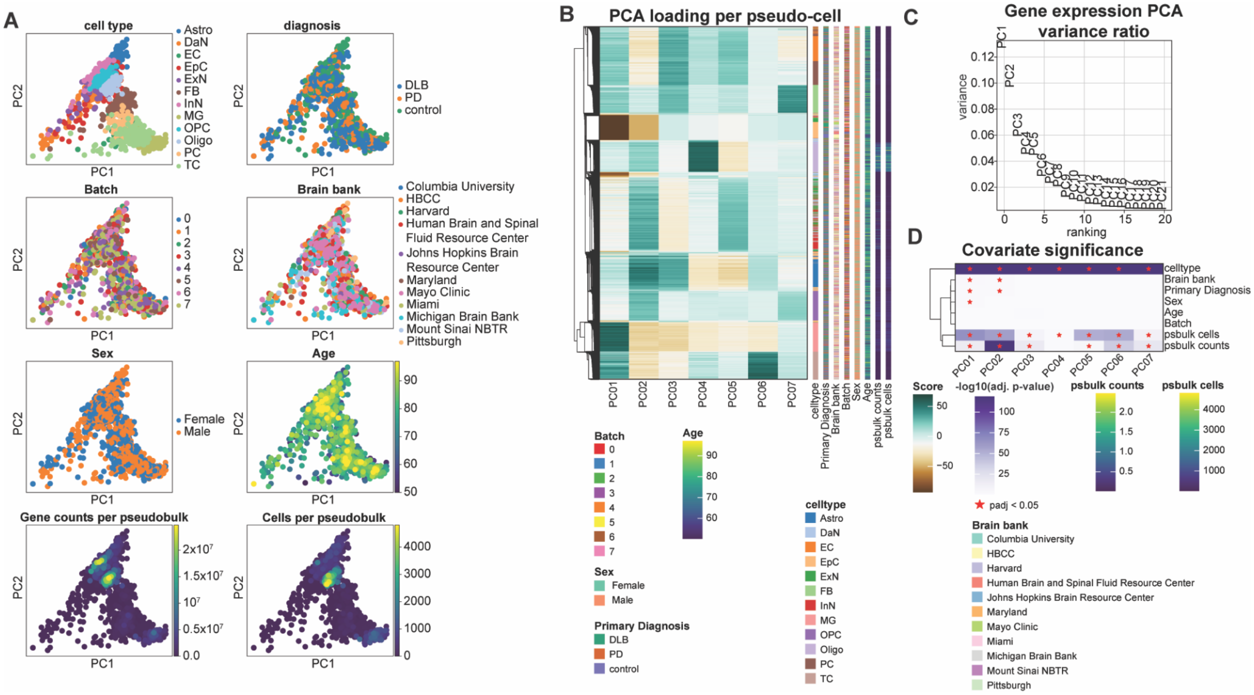



### Figure S8: Verification of pseudobulking covariates

A) Pseudobulked gene expression data plotted for PCA dimensions PC1 and PC2. Subpanels colored by cell type, diagnosis, batch, brain bank, sex, age, gene counts per pseudobulk, and cells per pseudobulk. B) PCA loading score per pseudobulked sample-cell type for the first seven PCs. Loadings are colored from negative (brown) to positive (teal). C) Ranked variance ratios of PCs 1 through 21. D) Significance of covariate terms for the first seven PCs.
